# Retron ADP-ribosyltransferases target translation release factors to defend against phages

**DOI:** 10.64898/2026.12.06.771716

**Authors:** Federico Corona, Sophie Moggridge, Panagiotis Spatharas, Wenhao Xu, Joseph M. Dobbs, Tara Bartolec, Katharina Jetzinger, Isabelle Becher, Nicolai Karcher, Kejia Li, Alessio Ling Jie Yang, Jennifer J. Schwarz, Jasmin Jansen, Matthias Wilmanns, Günter Kramer, Julia Mahamid, Mikhail M. Savitski, Athanasios Typas

**Affiliations:** Molecular Systems Biology Unit, European Molecular Biology Laboratory, Heidelberg, Germany; Collaboration for joint PhD degree between EMBL and School of Life Sciences, University of Dundee, Dundee, UK; Hamburg Unit, European Molecular Biology Laboratory, Hamburg, Germany; Collaboration for joint PhD degree between EMBL and Faculty of Biosciences, Heidelberg University, Heidelberg, Germany; Center for Molecular Biology of the University of Heidelberg (ZMBH), DKFZ-ZMBH Alliance, Heidelberg, Germany; Proteomics Core Facility, European Molecular Biology Laboratory, Heidelberg, Germany; Cell Biology & Biophysics Unit, European Molecular Biology Laboratory, Heidelberg, Germany

## Abstract

Post-translational modifications play a key role in host-pathogen interactions. Although numerous mammalian ADP-ribosyltransferases are known to target viral proteins during infection, ADP-ribosylation as a bacterial defense mechanism against phages has only been reported for nucleic acid targets. Here, we show that the toxic effectors of the largest family of retron bacterial defense systems, Retron cold-anaerobic toxins (RcaTs), specifically ADP-ribosylate host release factors RF1 and RF2, leading to translation arrest. ADP-ribosylation occurs at a conserved histidine, immediately adjacent to their conserved catalytic GGQ motif required for peptidyl-tRNA hydrolysis. Using Retron-Sen2 as a model, we demonstrate that RcaT is recruited to the ribosome by the ribosomal protein L7/L12, which facilitates access to release factors. Release factor ADP-ribosylation prevents nascent-polypeptide release, arresting translation at the termination codon, and triggers extensive ribosome collisions, as revealed by ribosome profiling and cryo-electron tomography. This specific histidine ADP-ribosylation of release factors also occurs by toxic RcaT retrons during phage infection and is essential for antiviral defense. At the same time, phages encode a plethora of release factors that lack the targeted histidine. We show that two such homologues can bypass RcaT toxicity and thereby circumvent retron-mediated immunity. Together, these findings establish release factor-specific ADP-ribosylation as a strategy to disable ribosome translation termination during host-pathogen interactions.

## Introduction

Post-translational modifications are used by both the host and the pathogen to control host cellular processes during infection, often in a reversible manner^1,2^. One of the most prominent modifications is ADP-ribosylation, in which ADP-ribose (ADPr) is transferred from NAD^+^ to a target protein or nucleic acid. For example, mammalian cells use a variety of ADP-ribosyltransferases (ARTs conferring mono-/poly-ADP-ribosylation) to modify thousands of proteins, as well as viral RNA and proteins, in response to viral infection^3–5^. In turn, viruses carry macrodomain proteins to remove the ADPr modification in an effort to circumvent host defenses^6–8^. Although NAD^+^ is also emerging as a central molecule in the arms race between bacteria and their viruses, phages^9–13^, less is known about how ADP-ribosylation is used by bacteria to defend against viruses. The only known examples involve ADP-ribosylation of phage DNA^14^ or RNA^15^.

Retrons are widespread bacterial defense systems with a common architecture, in which a reverse transcriptase (RT) and its multicopy single-stranded DNA (msDNA) product together neutralize^16^ a variety of co-encoded effectors^17,18^. Upon infection, the effector is activated in different ways to aid the host fight the infection via abortive infection^16,17,19–21^. Type II retrons, the largest family of bacterial retrons^17^, feature an effector with a nucleoside 2’-deoxyribosyltransferase-like (NDT-like) catalytic domain. These effectors, also known as retron cold-anaerobic toxins (RcaTs)^16^, have been shown to consume NAD⁺ and undergo auto-ADP-ribosylation^22,23^. Although all characterized RcaT proteins retain the same catalytic activity, they exhibit differential toxicity^16,23^, a property inherently linked to their oligomeric state^23^. Non-toxic representatives, like RcaT-Eco1, are dimeric, whereas toxic counterparts, such as RcaT-Sen2 and RcaT-Eco9, assemble into higher oligomers via a dimer-dimer interface^23^. This differential toxicity implies that toxic RcaTs have different cellular targets from non-toxic ones, like RcaT-Eco1, which has been proposed to transfer ADPr to DNA^22^.

Here, we demonstrate that toxic RcaTs inhibit protein synthesis via their protein ADP-ribosyltransferase activity. They specifically target release factors 1 and 2 (RF1, RF2) at a conserved histidine residue, adjacent to their catalytic GGQ motifs. Using in vitro translation assays, ribosome profiling, proteomics and cryo-electron tomography, we show that RcaT-mediated ADP-ribosylation of RFs leads to ribosome stalling at termination, increasing ribosomal collisions, occasional readthrough and non-functional ribosomal rescue. The same specific ADP-ribosylation of RFs occurs during phage infection in cells carrying the toxic Retron-Sen2 (or -Eco9), helping the host to shortcut the infection cycle via abortive infection. However, by carrying RF variants that lack the targeted histidine, phages can circumvent the toxicity of RcaT effectors, and thereby the immunity of this family of retrons.

## Results

### Toxic RcaTs ADP-ribosylate release factors at a conserved histidine residue

Toxic type II retron effectors, such as RcaT-Sen2 and RcaT-Eco9, inhibit bacterial growth when expressed alone and upon retron activation^16^. To gain better insight into the stress imposed on the cell, we profiled the cellular proteome after induction of the two toxic RcaTs, their catalytically inactive variants, and of RcaT-Eco1, which represents a divergent class of dimeric type II retron effectors that lack toxicity on their own^16,23^. The alternative ribosome-rescue factor A (ArfA), a hallmark of arrested ribosomes that cannot terminate^24^, accumulated in cells expressing the two toxic RcaTs, but in none of the other cases (Fig. 1a). ArfA is induced when the primary trans-translation system of tmRNA-SmpB cannot cope with termination of stalled ribosomes^25,26^. The 72-residue-long ArfA can then recruit RF2 to the ribosome, acting as a functional equivalent of a stop codon, for peptidyl-tRNA hydrolysis to occur^27–30^. This suggested that toxic RcaTs impair translation to stop growth. Given that all characterized RcaTs exhibit auto-ADP-ribosylation activity^22,23^, we reasoned that toxic RcaTs should transfer their ADPr to a target other than DNA in order to cause translation stalling.

**Figure 1.**
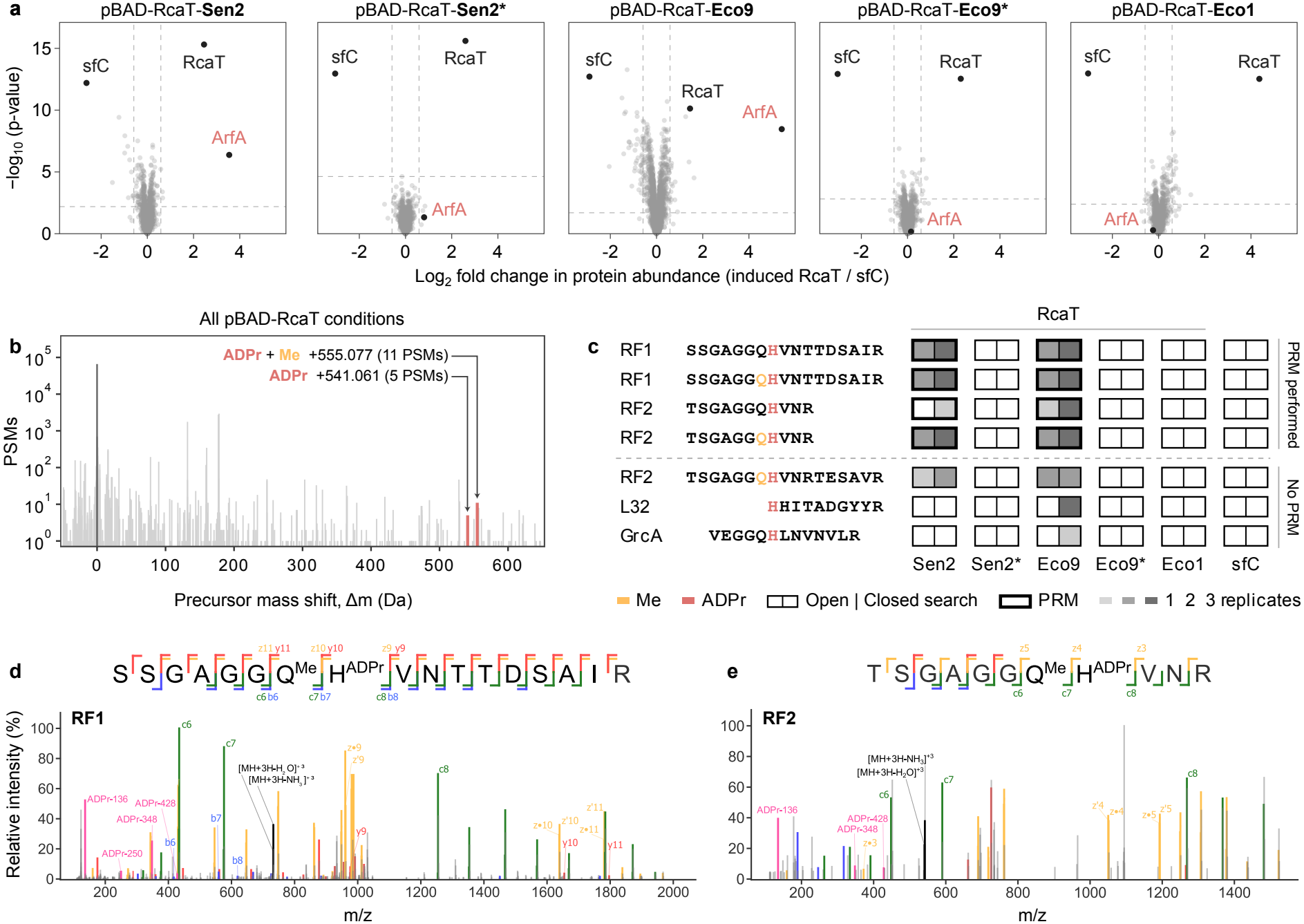
Toxic RcaT effectors inhibit protein synthesis by ADP-ribosylating release factors. **a**, *E. coli* expressing toxic RcaT variants shows hallmarks of stalled protein synthesis. Proteome-wide analysis of cells expressing different RcaT variants (Methods) compared to sfCherry2 (sfC) controls. ArfA (red) increases with toxic RcaT-Sen2 and RcaT-Eco9, but not with RcaT-Eco1 or the catalytically inactive variants RcaT-Sen2^E^^107^^Q^ (RcaT-Sen2*) and RcaT-Eco9^E102Q^ (RcaT-Eco9*). *n* = 3 biological replicates per condition. *P* values were calculated using a two-sided Wald test and adjusted with Benjamini–Hochberg method. Y-axis displays unadjusted *P* values, horizontal dashed lines mark adjusted *P* value threshold of 0.05 for each comparison. **b**, Precursor mass-shift (Δm) distribution of all peptide-spectrum matches (PSMs) reveals ADPr modifications in proteins of cells carrying toxic RcaTs. Cells from the same conditions as in **a** were analyzed by data-dependent acquisition (DDA) after ADPr enrichment. PSMs were assigned with an open modification search (any modification on any residue) allowing mass shifts from −150 to +2,000 Da, and Δm values from all conditions and replicates were pooled into a single distribution, binned at 0.01 Da. Two peaks (red) corresponding to ADPr and ADPr plus methylation were identified; unmodified PSMs are shown in dark grey. The spectra underlying both peaks derive exclusively from cells expressing catalytically active RcaT-Sen2 or -Eco9. Site localization is shown in Extended Data Fig. 1b. **c**, Toxic RcaTs ADP-ribosylate release factors RF1 and RF2 at a histidine residue adjacent to their catalytic GGQ motif. All ADPr peptides detected across different conditions are shown (Methods). In each box, the left and right halves correspond to the open and closed DDA searches, respectively; shaded intensity corresponds to the number of replicates in which the peptide is detected; modified residues are colored (ADPr on His, methyl on Gln); thick border signifies detection by targeted acquisition (parallel reaction monitoring – PRM). Peptides below the dotted line were detected in DDA only or represent a missed cleavage variant of the RF2 peptide and were not assayed by PRM. 1% protein-level false discovery rate (FDR) was applied. **d,e**, Annotated EThcD MS2 spectra from RcaT-Sen2 DDA runs unambiguously localize the ADP-ribosylation at the histidine next to the catalytic GGQ-motif of RF1 and RF2. Ions that localize ADP-ribosylation and methylation are labelled. b ions, blue; c, green; y, red; z•/z′, orange; ADPr marker ions (*m/z* 136, 250, 348, 428), pink; precursor neutral losses, black; unassigned peaks, grey.

To investigate whether toxic RcaTs may transfer their ADPr to protein targets, we developed an unbiased ADP-ribosylation proteomics approach based on our recently established glycoprofiling (DQGlyco) enrichment strategy^31^. Since DQGlyco captures glycopeptides through their cis-diol moieties, it could be adapted for ADP-ribosylated peptides, which present the same diol chemistry on the terminal ribose of ADPr (Extended Data Fig. 1a). We analyzed enriched peptides by Electron-Transfer/Higher-Energy Collision Dissociation (EThcD) for reliable identification and localization of ADP-ribosylation sites^32^. To avoid biasing the search towards known modification chemistry, we first analyzed the data with an open modification search (MSFragger^33^) allowing for all possible mass shifts. Two peaks consistent with ADP-ribosylation, either alone or concurrently with methylation, were evident in the histograms of the precursor mass shifts identified by the open search. These originated from the catalytically active RcaT-Sen2 and RcaT-Eco9 expressing cells, but not from cells expressing their catalytically inactive counterparts or RcaT-Eco1 (Fig. 1b, Extended Data Fig. 1b). Strikingly, ADP-ribosylated peptides mapped almost exclusively to the two bacterial translation release factors RF1 (PrfA) and RF2 (PrfB) for both toxic RcaTs, with the modification localizing to the histidine directly adjacent to their universally conserved GGQ catalytic motif (Extended Data Fig. 1b). The targeted histidine is crucial for the catalytic activity of RFs^34,35^. The accompanying methylation is consistent with the PrmC-mediated N5-methylation of the GGQ glutamine, a conserved modification of both RFs required for efficient translation termination in vivo^36^.

We confirmed the specificity of RcaT-Sen2- and RcaT-Eco9-mediated ADP-ribosylation of the two RFs by performing a more rigid closed MSFragger search of the data, allowing for ADPr and methylation as variable modifications (Fig. 1c-e). By contrast, RcaT-Eco1 showed no ADPr modification of RF1/RF2 or any other protein (Fig. 1c), suggesting that protein ADP-ribosylation is not a conserved property of every RcaT effector. Finally, we developed a targeted parallel reaction monitoring^37^ (PRM) assay for both ADP-ribosylated RF peptides, which unequivocally confirmed their presence in the catalytically active RcaT-Sen2 and RcaT-Eco9 conditions, and their absence from the catalytic mutants and RcaT-Eco1 (Fig. 1c, Supplementary Table 1). Hence toxic RcaTs specifically ADP-ribosylate the two bacterial RFs at the conserved histidine flanking their GGQ catalytic motif. This conserved flexible loop of the RFs reaches the peptidyl transferase center (PTC) to catalyze the hydrolysis and release the finished polypeptide chain from the tRNA (Fig. 2a).

**Figure 2.**
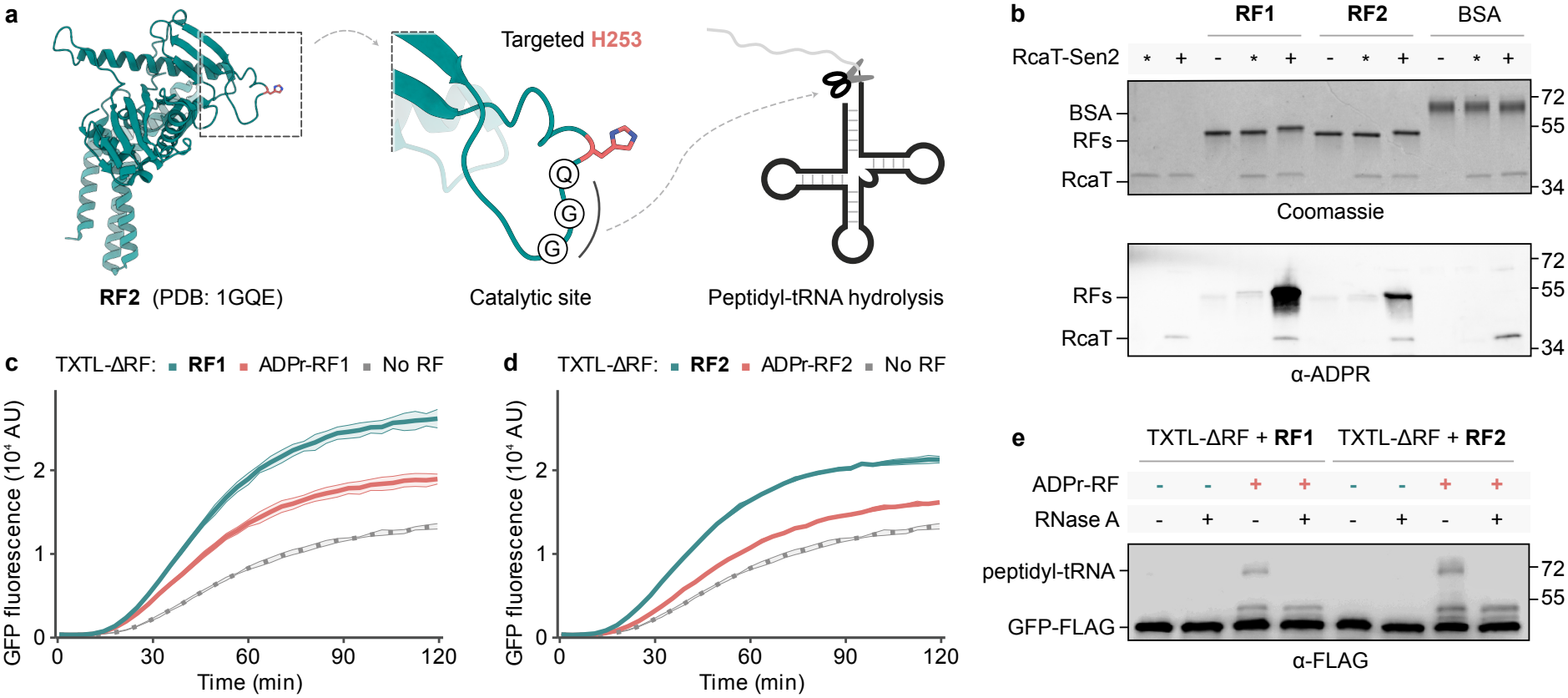
Release factor ADP-ribosylation impairs translation in vitro. a, The GGQ motif promotes peptide release during translation termination. The RF2 structure (PDB: 1GQE^78^; teal) highlights the GGQ motif and RcaT-targeted H253 (red), which enter the ribosomal PTC to catalyze peptidyl-tRNA hydrolysis and release the nascent polypeptide chain. **b,** Toxic RcaT-Sen2 directly ADP-ribosylates RF1 and RF2 in vitro. Coomassie staining shows subtle RF mobility shifts with active RcaT-Sen2 (+), but not with RcaT-Sen2 (*) or without RcaT-Sen2 (−). Anti-ADPr immunoblotting confirms modification. Bovine serum albumin (BSA) serves as a negative control. **c-d,** ADP-ribosylation of RFs impairs protein production. GFP fluorescence was monitored during cell-free transcription–translation (TXTL) of a UAA-terminated SUMO–GFP–FLAG, using the PURExpress release-factor-depleted (ΔRF) reactions supplemented with RF1 in **c** or RF2 in **d** (teal), their ADP-ribosylated counterparts (red), or no RF (grey; basal expression from TXTL-ΔRF). **e,** Release-factor ADP-ribosylation impairs peptide release at stop codons. Anti-FLAG immunoblotting of reactions from **c** and **d** reveals an RNase A-sensitive species consistent with peptidyl-tRNA being stuck at the end of the nascent polypeptide chain. Detection of the C-terminal FLAG tag indicates that translation reached the end of the SUMO3–GFP–FLAG coding sequence. Additional RNase A-resistant bands are consistent with protein products stemming after −1 and +1 frameshifting at the stop codon (Extended Data Fig. 2h). Experiments in **b–e** were performed in two replicates (*n* = 2).

### RcaT-Sen2 mediated ADP-ribosylation of RFs impairs translation termination in vitro

To test whether toxic RcaTs can directly ADP-ribosylate RFs, we reconstituted the reaction in vitro using purified catalytically active and inactive RcaT-Sen2, together with RF1 and RF2 (Extended Data Fig. 2a-c, Methods). In the presence of NAD⁺, catalytically active RcaT-Sen2 underwent auto-ADP-ribosylation and modified both RF1 and RF2 (Fig. 2b), consistent with a possible ping-pong mechanism analogous to that proposed for RcaT-Eco1-mediated DNA ADP-ribosylation^22^. We then assessed the effect this modification has on translation by using the PURExpress cell-free transcription–translation system lacking RF factors (TXTL-ΔRF) and *gfp* tagged with a C-terminal FLAG tag as DNA template. Purified RFs were supplemented exogenously before or after RcaT-mediated ADP-ribosylation. For both RF1 and RF2, ADP-ribosylation led to a drastic impairment of GFP translation (Fig. 2c-d), with the effect being more pronounced when the residual RF present in the TXTL-ΔRF kit was pretreated with RcaT-Sen2 (Extended Data Fig. 2d-g). Importantly, the C-terminal FLAG allowed us to directly probe whether ADP-ribosylation of RFs affected their ability to release the full GFP-FLAG peptide from the tRNA. We detected a slower migrating, RNase A-sensitive band in the anti-FLAG western blot, only in the presence of ADP-ribosylated RFs (Fig. 2e). This is consistent with the peptidyl-tRNA being retained on the full polypeptide when RFs are ADP-ribosylated. In contrast, two slower migrating bands that were insensitive to RNase-A treatment are congruent with readthrough and −1 or +1 frameshifting at the stop codon (Fig. 2e, Extended Data Fig. 2h). In summary, RcaT directly ADP-ribosylates RF1 and RF2, leading to translation termination impairment, as shown by an overall lower protein production, inability to release the full peptide from the tRNA, and partial translation readthrough.

### RcaT-Sen2 is recruited to the ribosome via interactions with L7/L12

We wondered whether toxic RcaTs can bind to the ribosome to gain access to incoming RFs during translation termination. Consistent with such a scenario, only catalytically inactive RcaT-Sen2*-His, but not sfCherry2-His, co-sedimented with the ribosomal pellet through a sucrose cushion (Fig. 3a). To gain insight into its putative ribosome binding site, we used purified RcaT-Sen2* in a high-throughput peptide-centric local stability assay (HT-PELSA), which combines limited proteolysis with mass spectrometry^38^. Established to map proteome-wide interactions of ligands, HT-PELSA can also be used to probe protein-protein interactions in cell lysates supplemented with purified proteins of interest. We found peptides from two ribosomal proteins, L7/L12 and S16, to be preferentially stabilized in the presence of RcaT-Sen2* (Fig. 3b). L7/L12 are two protein isoforms that form the flexible ribosomal stalk that recruits several translation factors (GTPases, such as initiation factor 2, elongation factors Tu and G, RF3) to the ribosome^39,40^. Importantly binding to L7/L12 would allow RcaT to reach the PTC and RFs, in stark contrast to S16 (Fig. 3c).

**Figure 3.**
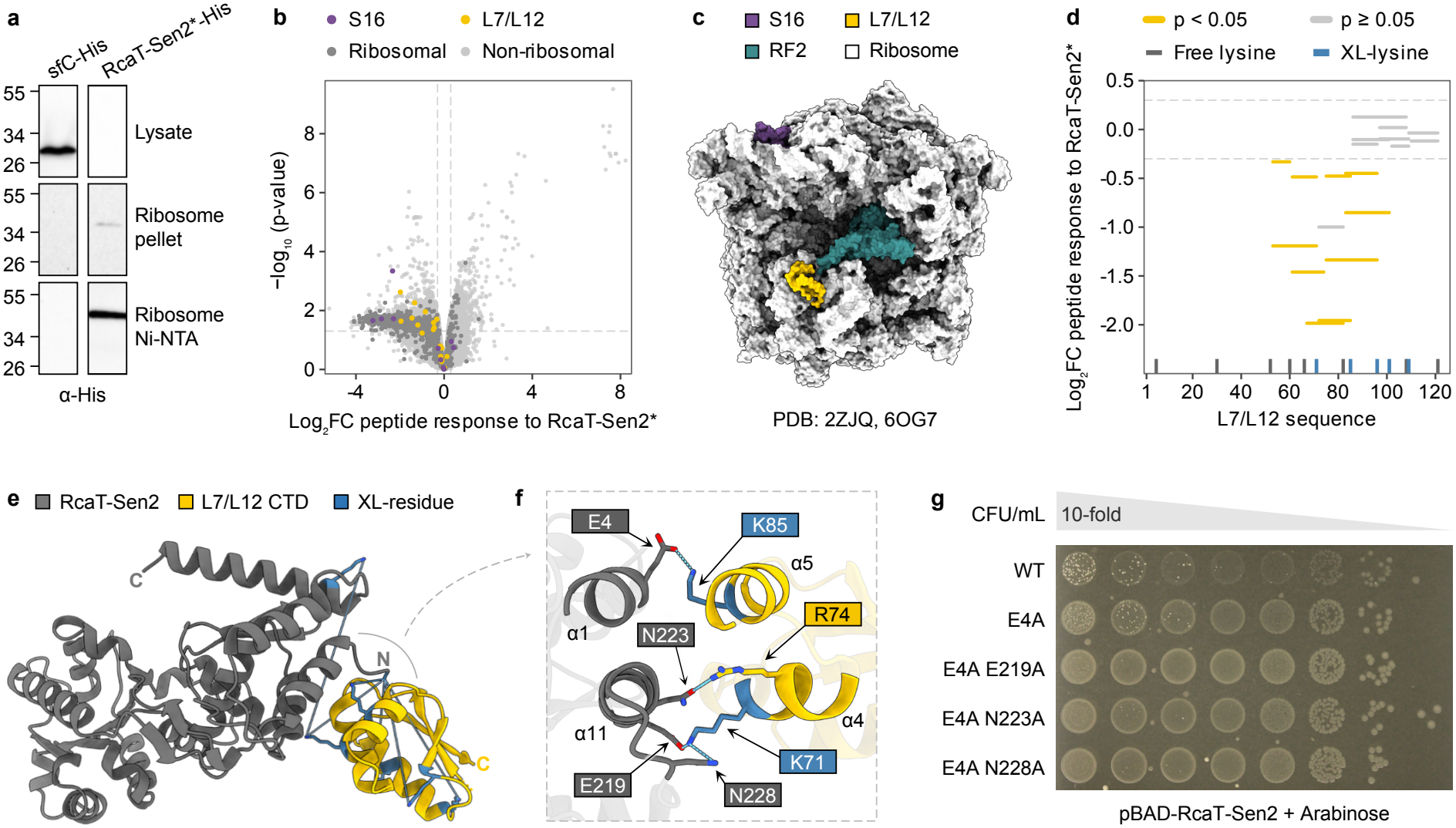
L7/L12 recruits RcaT-Sen2 to the ribosome near RF1 and RF2. a, RcaT-Sen2 associates with the ribosomal fraction. Anti-His immunoblotting detects catalytically inactive RcaT-Sen2 (RcaT-Sen2*-His), but not sfCherry2-His (sfC-His; control), in the sucrose-cushion ribosome pellet and its Ni-NTA eluate. The image is representative of three biological replicates. **b,** RcaT-Sen2* stabilizes peptides from ribosomal proteins S16 and L7/L12, indicating direct protein-protein interactions. Overall, ribosomal proteins (dark grey) are preferentially stabilized. HT-PELSA was performed in whole-cell *E. coli* lysate with 5 µM purified RcaT-Sen2*; negative log_2_FC indicates stabilization. *P* values calculated as inf Fig. 1a. The dashed line indicates adjusted *P* = 0.05. **c,** In contrast to S16, L7/L12 lies next to RF2 and the PTC. S16 (violet), L7/L12 (yellow) and RF2 (teal) are mapped onto a composite ribosome structure (white) assembled from PDB entries 2ZJQ and 6OG7. **d,** RcaT-Sen2 engages the L7/L12 C-terminal region. The L7/L12 protein sequence is shown on the x-axis, horizontal bars show the log_2_FC values and sequence coverage of peptides measured by HT-PELSA. Grey and blue marks indicate free and crosslinked lysines to RcaT-Sen2 by XL-MS, respectively (see e-f). Peptide stabilization and crosslinking converge on the same L7/L12 region. **e,f,** XL-MS supports a homology-based RcaT-Sen2–L7/L12 model. The model contains RcaT-Sen2 (grey) and the L7/L12 (yellow; only CTD shown here) and was derived from an AlphaFold 3 prediction of the homologous RcaT-Eco9–L7/L12 complex (Extended Data Fig. 3f). Connecting lines represent experimentally detected crosslinks. All interprotein crosslinks satisfy the BS3 distance constraints (Supplementary Table 2). The model predicts a candidate RcaT-Sen2–L7/L12 interface with the close-up highlighting candidate interacting residues (**f**); dashed cyan lines indicate putative contacts. **g,** Combining E4A with additional substitutions at the predicted interaction interface reduces RcaT-Sen2 toxicity. Tenfold serial-dilution spot assays of cells expressing RcaT-Sen2, E4A, or E4A combined with E219A, N223A or N228A from an arabinose-inducible promoter on LB agar containing arabinose. The image is representative of three biological replicates.

The L7/L12 peptides stabilized and protected from proteolysis in the presence of RcaT-Sen2* mapped to the same protein region, pointing to a potential interaction interface (Fig. 3d). In contrast, S16 exhibited a less consistent pattern of peptide stabilization (Extended Data Fig. 3a), which together with its location in the ribosome, led us to disregard it as spurious binding. We used cross-linking mass spectrometry (XL–MS) to identify intermolecular contacts between purified L7/L12 and RcaT-Sen2* (Extended Data Fig. 3b). All L7/L12 residues involved in interprotein cross-links mapped to the region identified by HT-PELSA (Fig. 3d), while RcaT-Sen2 residues mapped to its DNA-binding domain (DBD; Extended Data Fig. 3b). Using a high-confidence RcaT-Eco9–L7/L12 prediction as a reference, we built a model of the RcaT-Sen2–L7/L12 complex (Fig. 3e,f and Extended Data Fig. 3c–f). We then mapped the observed interprotein cross-links onto the model (Fig. 3e). All interprotein cross-links and most intraprotein cross-links fell below the 30 Å distance threshold imposed by the crosslinker arm length^41^ (Supplementary Table 2). Mutating single or double RcaT-Sen2 interface residues to alanine reduced its toxicity, with E4A playing the most prominent role (Fig. 3g, Extended Data Fig. 3i). This implies that although toxic RcaTs can alone modify RFs (Fig. 2b), they use their binding to the ribosomal stalk to improve their reach and toxic ADP-ribosylation of RFs.

### RcaT-Sen2 causes ribosome collisions and accumulation at transcript ends

To characterize how RcaT-Sen2 activity impacts translation in vivo, we looked into the ribosomes of exponentially growing cells shortly after inducing RcaT-Sen2 expression (10 mins), or RcaT-Sen2* and sfCherry2 as negative controls. Polysome profiling revealed that RcaT-Sen2 overexpression led to a decrease in polysome-to-monosome ratio and in the proportion of 50S ribosomal subunits compared to control samples (Fig. 4a; Supplementary Table 3). The 30S peak was also broader (Fig. 4a), and proteomic analysis indicated that the corresponding fraction was enriched in several 50S ribosomal proteins (Extended Data Fig. 4). Together, the observations suggest a defect in active translation and ribosome recycling. A closer examination of the proteome content of the different gradient fractions revealed that when compared to overexpression of its inactive version, RcaT-Sen2 led to enrichment of ribosome rescue (SmpB, Hsp15) and assembly factors (ObgE, RimM, RbfA), as well as antitoxins of protein translation toxins (RelB, YefM) in the monosome and polysome fractions. Consistent with the whole cell proteomics (Fig. 1a), ArfA accumulated in the 30S and 50S ribosomal subunit fractions of RcaT-Sen2-expressing cells (Extended Data Fig. 4), suggesting ribosomal collisions. To further investigate the presence of such collisions, we treated the same ribosome samples with micrococcal nuclease (MNase). MNase digests all accessible mRNA and resolves polysomes to monosomes, but cannot resolve collided ribosomes, as they shield the intervening mRNA. Such MNase-resistant collided disomes and trisomes were evident only during RcaT-Sen2 overexpression (Fig. 4b).

**Figure 4.**
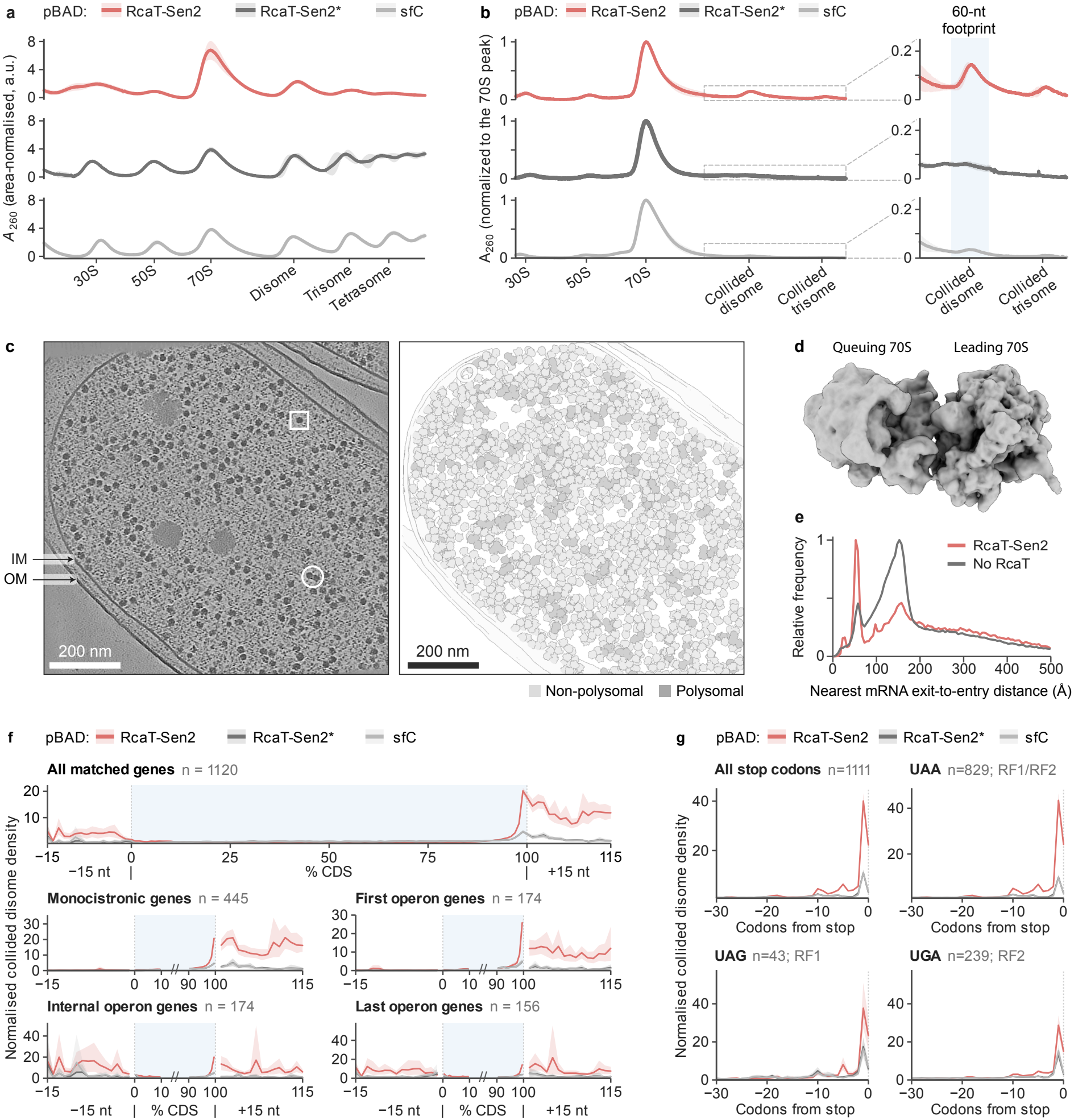
RcaT-Sen2 causes ribosome collisions and accumulation at gene ends. **a**, Polysome profiles of *E. coli* expressing RcaT-Sen2, RcaT-Sen2* or sfCherry2 (sfC) point to defects in translation and ribosome recycling. Cells were grown in M9 minimal medium supplemented with maltose and protein expression was induced for 10 min before lysates were prepared and separated on sucrose gradients (Methods). Polysome profiles of lysates in 5-45% sucrose gradient. Traces were aligned on the 70S peak, baseline-corrected and normalized to the total ribosome area (30S to tetrasome), so that profiles with the same ribosome content have equal area (Methods). Lines show the mean and shaded areas the s.d. of *n* = 3 biological replicates. **b**, Sucrose-gradient profiles of the same samples after micrococcal nuclease (MNase) digestion reveal ribosomal collisions for RcaT-Sen2. Intensities are normalized to the 70S peak. Insets on the right enlarge the boxed collided-ribosome region. *n* = 2 biological replicates. **c**, Cryo-ET maps polysomal ribosomes in RcaT-Sen2-expressing cells. A denoised tomographic slice and corresponding segmentation are shown, with non-polysomal and polysomal ribosomes in light and dark grey, respectively. In the tomographic slice, the inner and outer membranes are indicated (IM, OM, respectively), as well as a representative monosome (box) and disome (circle). Scale bar, 200 nm. **d**, Subtomogram average of 70S-70S pairs from RcaT-Sen2-expressing cells is consistent with a canonical paused/collision geometry. The leading and queuing 70S ribosomes are labelled. **e**, Relative-frequency distributions show that the nearest mRNA exit-to-entry distance of 70S-70S pairs is shorter in RcaT-Sen2-expressing cells, indicating potential ribosome collisions. RcaT-Sen2-expressing cells (55 tomograms) and no-RcaT control cells (277 tomograms) were quantified from the cryo-ET data. A pronounced peak (50-70 Å) indicates that closely interacting ribosomes are substantially more abundant in RcaT-Sen2-expressing cells. The smaller peak at shorter distances may reflect hibernating 100S ribosome dimers. For nearest neighbors more than 70 Å apart, the cryo-ET distance measurements alone cannot establish whether they belong to the same polysome. **f**, Profiles of ribosome density for collided disome footprints from **b** (see Methods and Extended Data Fig. 7a for the 30mer footprint data). Profiles along the coding sequence (CDS). Only genes detected in both the 30mer and collided disome libraries were included (matched gene set), with a coverage threshold of 0.1 reads per codon. Profiles are shown for all matched genes and by position within an operon – lines indicate the mean of two biological replicates and shaded bands show 95% confidence intervals (bootstrapping). The CDS is scaled to 100 bins of 1% of its length (shaded area- see Extended Data Fig. 7a for entire CDS). Vertical dotted lines mark the start and stop codons. 15 nucleotides upstream of the start codon and downstream of the stop codon are shown at single-nucleotide resolution. **g**, Normalized ribosome density over the 30 codons preceding the stop codon (position 0) for collided disome footprints indicates ribosome accumulation at stop codons for RcaT-Sen2-expressing cells, independent of the stop codon identity. See Extended Data Fig. 7b for corresponding 30mer footprint data. Lines in profiles are shown as in f.

We then used cryogenic electron-tomography (cryo-ET) to resolve the functional states of the ribosome in RcaT-Sen2-expressing cells. We annotated ribosomes in the tomograms and performed structural analysis that yielded consensus maps of free 30S and 50S subunits, 70S ribosomes and 70S pairs in resolutions of 4.81-9.99 Å, alongside a variety of functional states (Extended Data Fig. 5, Supplementary Table 4). Fitting a reference collided-ribosome structure (PDB 8RCM^42^) to the 70S–70S map indicated that the leading and queuing ribosomes adopted a canonical paused/collided geometry (Fig. 4d, Extended Data Fig. 6a). We next used the refined positions of neighboring 70S particles to identify putative monosome and polysomal arrangements. The distance from each ribosome’s mRNA exit site to its nearest-neighbor mRNA entry site showed a pronounced peak at 50–70 Å specifically in RcaT-Sen2-expressing cells, further supporting an increase in ribosome collisions in vivo (Fig. 4e). Additionally, leading ribosomes in RcaT-Sen2-expressing cells were markedly enriched in an EF-Tu-bound decoding state compared to the control sample, suggesting stalled translation (Extended Data Fig. 6b). Interestingly, we detected no RF-bound termination state, in agreement with the proteomics analysis of the polysome-profiling fractions that showed no increase of RF in monosomes and polysomes of RcaT-Sen2-expressing cells (Extended Data Fig. 4). Impaired RF engagement could favor persistence of a decoding-like state, although the maps alone cannot establish whether these ribosomes were positioned at stop codons.

When focusing on the free ribosomal subunits, we noted an additional density in the PTC of the 50S of RcaT-Sen2 expressing cells relative to the control 50S complexes, although we could not confidently assign its identity (Extended Data Fig. 6c). Classification of 30S particles resolved four initiation intermediates containing IF3, IF1/2/3, IF1/2/3 and initiator tRNA, or IF1/2 and initiator tRNA (Extended Data Figs. 5c and 6d–g). A markedly high fraction (74%) of late-stage 30S initiation intermediates with IF1/2/3 and initiator tRNA in RcaT-Sen2-expressing cells suggests a defect in these complexes that prevents them from progressing to the initiation competent IFs 1/2 tRNA state. This state normally occurs immediately after start codon recognition. Collectively these results point to malfunctioning ribosome recycling that results in free ribosome states that cannot reinitiate translation.

Finally, we used the collided disome fractions after MNase-treatment for ribosome profiling^43,44^. Sequencing the protected 60 nucleotide footprints of collided disomes revealed an enrichment of ribosomal density near the start and end of gene transcripts specifically for cells expressing RcaT-Sen2 (Fig. 4f, Supplementary Table 5). As bacterial genes are often organized in operons, this can result in operonic genes having overlapping stop and start codons. To distinguish whether ribosomes were stalled at the start or end of gene transcripts, we repeated the same analysis after stratifying genes based on their operon architecture. Monocistronic or first operon genes exhibited enrichment of ribosomal density only near gene ends for cells expressing RcaT-Sen2 (Fig. 4f, Extended Data Fig. 7a), consistent with the stalling at stop codons and readthrough we observed in the in vitro translation assay (Fig. 2e; Extended Data Fig. 2h). In contrast, internal or last genes in operon retained the enrichment at both gene starts and ends (Fig. 4f, Extended Data Fig. 7a), indicating that the signal at start sites comes from ribosomes stalled at the stop codon of the previous gene and/or possible readthrough. Plotting the ribosome sequencing data for the last 30 codons of all genes verified that stalling did occur at the stop codon, regardless of the stop codon and its specificity for RF1 or RF2 (Fig. 4g). We observed the same trends in analysis of 30mer footprints from the total translatome for cells expressing RcaT-Sen2 (Extended Data Fig. 7a-b). Together, these results indicate that ribosomes of RcaT-Sen2-expressing cells are stalled at stop codons, leading to ribosome collisions and translation impairment. The cell tries to recycle the stalled ribosomes in non-productive ways, via mechanisms and pathways that remain to be identified.

### Toxic type II retrons defend against phage by ADP-ribosylation of RFs

Having established that toxic RcaTs specifically target RFs, promoting ribosome stalling at stop codons, collisions and ultimately impairing translation, we asked whether this mechanism was relevant during phage infection. To this end, we used cells expressing Retron-Sen2 or Retron-Eco9 under their native promoters, or sfCherry2 as control, and infected them with phage Lust^45^ which is defended by both retrons. Comparing the full proteome of these cells before and 20 mins after infection revealed ArfA upregulation in cells carrying Retron-Eco9, but not in control cells (Fig. 5a). ArfA was not detected in cells carrying Retron-Sen2, likely due to challenges of detecting ArfA via mass spectrometry that depends on detection of a single tryptic peptide (Methods). Phage proteins were significantly less abundant in infected cells carrying either retron compared to cells carrying the control plasmid, confirming that both retrons defend against Lust phage by restricting its propagation inside infected cells (Extended Data Fig. 8a). We then applied our established ADPr-enrichment protocol and targeted proteomics PRM assay to the infection samples, identifying an increase in the abundance of ADP-ribosylated RF1 and RF2 peptides only in cells carrying the native Retron-Sen2 or -Eco9, but not in control cells (Fig. 5b). Retron-Eco9, which is known to be more toxic^16^, exhibited higher basal ADP-ribosylation of RF1 and RF2 even before infection, suggesting that the system is partially active before it is triggered by the phage. Overall, these data demonstrate that the histidine ADP-ribosylation of the catalytic motif of RFs and the subsequent impairment of protein production also occur during phage infection. To confirm that these events are also key for retron anti-phage defense, we investigated how phages circumvent RF targeting by RcaT and if this helps them overcome retron defense.

**Figure 5.**
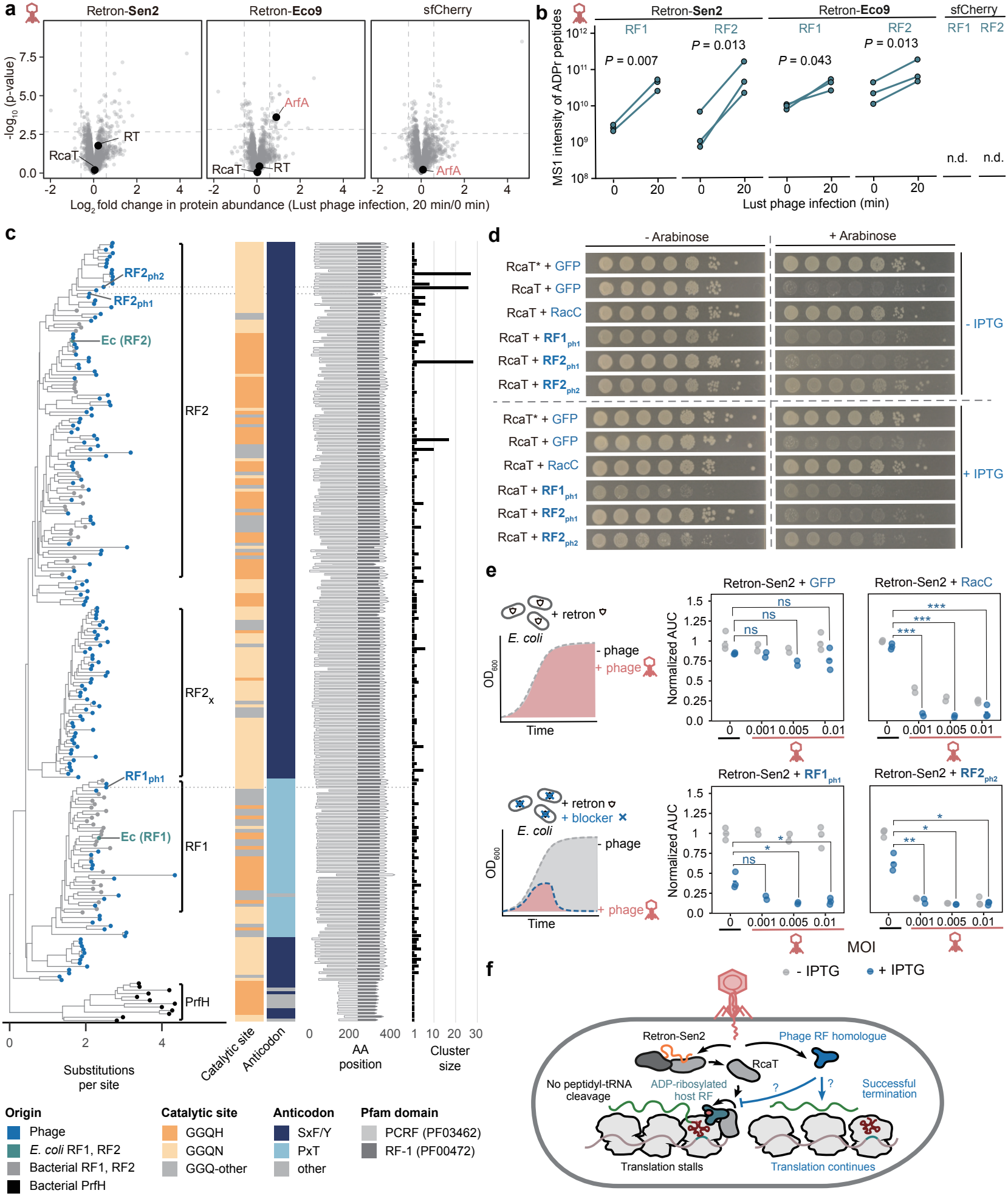
Toxic RcaT retrons defend against phage infection by ADP-ribosylating host RFs and phages counterattack by carrying their own RF homologues. a, Proteome-wide analysis of *E. coli* expressing Retron-Sen2 or Retron-Eco9 from their native promoters, or sfCherry2 (control) at 20 min post-infection with phage Lust relative to 0 min pre-infection. ArfA is highlighted in red, while RcaT and RT homologues are highlighted in black. *n* = 3 biological replicates per condition. *P* values were calculated, adjusted and plotted in volcano plots as in Fig. 1a. **b,** ADP-ribosylation of RF1 and RF2 by Retron-Sen2 and Retron-Eco9 increases after Lust infection. MS1 intensities of ADP-ribosylated peptides are shown. Lines connect paired replicates (*n* = 3). *P* values were calculated using a two-sided paired *t*-test, adjusted by the Benjamini–Hochberg method. n.d., not detected **c,** Phylogenetic tree of phage-encoded RF homologues. Experimentally tested candidates as well as *E. coli* RF1/RF2 reference sequences are highlighted. Phage RF homologues were determined through a domain-search in the curated viral sequence database (Methods), and dereplicated at 90% protein sequence identity (cluster). Only cluster centroids are shown in the tree; cluster size is indicated. Bacterial RF sequences were added to provide phylogenetic context (at most 1 copy per bacterial phylum, see also Extended Data Fig. 8b). RF1/RF2 clades were defined based on the most recent common ancestor (MRCA) of the bacterial sequences shown in this tree. The phage-specific RF2_x_ clade was defined manually. **d**, Overexpression of phage-encoded RF homologues blocks RcaT-Sen2 toxicity. *E. coli* strains carrying *P*_BAD_-RcaT together with *P*_tac_ GFP, RacC or RF variant were tenfold serially diluted and spotted onto LB agar plates under four conditions. Strains carrying *P*_BAD_-RcaT-Sen2* (RcaT*) and/or with *P*_tac_-GFP served as negative controls. RacC, a previously reported blocker of RcaT-Sen2^16^, served as positive control. Uncropped plate images and additional data are provided in Extended Data Fig. 8c. **e**, Phage RF homologues counteract Retron-Sen2 defense during phage infection. Left, schematic illustrations of the liquid phage infection assays. Right, normalized growth area under the curve (AUCs) of *E. coli* strains carrying *P*_native_-Retron-Sen2 together with *P*_tac_ GFP, RacC or RF variant, following phage Lust infection at the indicated multiplicities of infection (MOIs), with (blue) or without (grey) IPTG induction. Points represent individual replicates (MOIs 0 and 0.01: *n* = 3; MOIs 0.005 and 0.001: *n* = 2); horizontal lines indicate means. Significance was assessed using two-sided, unpaired Welch’s *t*-tests, comparing each condition with the uninfected (MOI 0), IPTG-induced control for the same construct. ns, *P* ≥ 0.05; \**P* < 0.05; \*\**P* < 0.01; \*\*\**P* < 0.001. *P* values, from left to right: 0.664, 0.141, 0.431, 0.00009, 0.00006, 0.0008, 0.058, 0.039, 0.035, 0.009, 0.014, and 0.013 (see also Extended Data Fig. 8d,e for full growth curves and additional negative controls). **f,** Proposed model of how Retron-Sen2 defends against phage via ADP-ribosylation of RFs and how phage-encoded RF homologues counteract this defense.

### RF variants lacking the targeted histidine allow phages to bypass Retron-Sen2 defense

Phages carry a plethora of both RF1 and RF2 homologues in their genomes, including an RF2 clade that is not found in bacteria (Fig. 5c, Extended Data Fig. 8b). We reasoned that an RF that is immune to the histidine ADP-ribosylation deposited by RcaT may help bypass its toxicity. Our phylogenetic analysis indeed revealed that several phage-encoded RFs retain the GGQ motif and the stop-codon specificity of bacterial RF1 and RF2, but have replaced the adjacent histidine with an asparagine or other residues (Fig. 5c, Extended Data Fig. 8b). We selected two such RF2 phage homologues, RF2_ph1_ and RF2_ph2_, and one RF1 homologue, RF1_ph1_, all carrying a GGQN motif, to test whether they inhibit RcaT toxicity and retron defense. Both RF2_ph2_ and RF1_ph1_ partially alleviated RcaT-Sen2 toxicity, and were themselves toxic when overexpressed (Fig. 5d, Extended Data Fig. 8c). In contrast RF2_ph1_ failed to counteract RcaT-Sen2 toxicity, but also caused no cellular toxicity itself, suggesting that it cannot compete with endogenous RFs. Consistent with their ability to counteract RcaT-Sen2 toxicity, RF2_ph2_ and RF1_ph1_ also helped phage Lust to bypass Retron-Sen2 defense when expressed from the host cell (Fig. 5e, Extended Data Fig. 8d-e). Thus, phages have evolved immune-to-modification RF variants to bypass inactivation of endogenous host RFs by ADP-ribosylation and thereby, circumvent toxic type II retron defense (Fig. 5f).

## Discussion

Translation inhibition has emerged as a prevalent strategy used by bacteria to abort phage propagation. Numerous defense systems target protein synthesis via different mechanisms, including cleavage^46,47^ and chemical modification of host tRNA^47^, degradation of phage transcripts^48,49^, proteolytic cleavage of translation factors and proteins^50^, and induction of ribosome stalling via synthesis of non-stop polypeptides^51^. We report here ADP-ribosylation of class I RFs by RcaT proteins, the effectors of the most common retron family, as a novel mechanism to halt phage replication via translation inhibition. RcaT-Sen2 ADP-ribosylates RFs at a conserved histidine residue next to their catalytic GGQ motif, leading to ribosome stalling and collisions at stop codons, occasional stop codon readthrough, and global translational arrest in infected cells to achieve population immunity against phage. This mechanism is specific to toxic RcaT proteins from retrons Sen2 and Eco9, and is not adopted by the non-toxic RcaT effector from Retron-Eco1, previously reported to hydrolyse NAD^+^ to ADP-ribosylate DNA^22^. We recently showed that RcaT toxicity is inherently linked to its oligomerization state, with toxic RcaT variants forming tetramers or higher oligomers by a dimer-dimer interface, whereas non-toxic ones remain dimeric^23^. Our findings suggest that tetramer-forming RcaT variants have emerged to enable targeting of RFs, and more broadly, that defense mechanisms diverge even within the same protein family of effectors.

Protein ADP-ribosyltransferases are commonly used by bacteria as secreted effectors to target the infected host or other bacteria. Some of the most notorious bacterial pathogen toxins are ADP-ribosyltransferases that target the eukaryotic elongation factor eEF2 (diphtheria toxin^52,53^ and *Pseudomonas* exotoxin A^54^) or G-proteins (*Vibrio cholerae*^55^ and *Bordetella pertussis* toxins^56^). Bacteria also use protein ADP-ribosyltransferases as part of their interbacterial warfare, with examples of T6SS-secreted effectors targeting EF-Tu^57^, specific tRNAs^58,59^, or even the divisome^58^ of attacked cells. To our knowledge, this is the first report of RF ADP-ribosylation, or more generally, of RF being the target of toxins in a host-pathogen setting. In contrast, there are many different ways besides ADP-ribosylation that elongation factors, tRNAs or the ribosome itself are targeted by toxins in bacterial cells; these include colicins^60,61^, T6SS effectors^62,63^, toxin-antitoxins^64–67^ and defense systems^17^. Similarly, very few antibacterials are known to target translation termination^68–70^, as opposed to other steps of protein synthesis. Moreover, their mode-of-action is different from the one we report here, as in these cases, RF has been reported to be trapped in the ribosome^68,71^. In the case of RcaT toxification, recycling of the stalled ribosomes occurs in a way that appears to be incompatible with translation re-initiation. The underlying mechanisms and whether other bacteria carry repair systems that can deal with such toxicity remain to be clarified. ArfA, which accumulates upon ribosome toxification from RcaT-Sen2, depends on RF2 to rescue stalled ribosomes^25,26^. As RcaT-Sen2 inactivates RF2, ArfA induction is likely insufficient to repair the damage.

In host-pathogen settings, the only known histidine ADP-ribosylation within a protein is that of diphthamide in elongation factor 2, where the residue is first converted to diphthamide to enable efficient ADP-ribosylation by the toxin^53,72^. ADPr on a native, unmodified histidine was only recently reported for mammalian SIRT6, outside the context of infection^73^. Thus, to our knowledge, ADP-ribosylation of a native histidine residue in a host-pathogen context, as characterized here for RF1 and RF2, is unprecedented. His-ADPr has, however, been encountered in bacterial immunity as a free metabolite rather than a protein modification, with the TIR domain of the type II Thoeris defense system conjugating free histidine to ADPr upon phage infection to generate a second messenger^74^. Links between ADP-ribosylation of proteins and free amino acids remain to be further studied, including the existence of physiological erasers of this histidine modification. Phages counter bacterial immunity in inventive ways, from proteins that sequester ADPr-derived immune signals^75^ to a growing arsenal of ARH, macrodomain and NUDIX hydrolases^76,77^, some of which may turn out to be erasers for ADPr marks deposited by retrons.

Phages encode diverse RF homologues, some of which are immune to the histidine ADP-ribosylation that toxic RcaTs bestow on bacterial RFs. Whether non-functional or truncated RF mimics allow phages to circumvent toxic type II retron defense remains to be seen. The exquisite diversity of phage RF variants implies that their bacterial counterparts may be a common target in phage-bacterial interactions. More broadly, the diversity of ribosomal proteins and translation factors that phages carry in their genomes implies that the ribosome is at the epicenter of the phage-bacterial battlefield. We anticipate that studying phage-bacterial interactions will unveil a multitude of new mechanisms by which the ribosome can be controlled, poisoned or repaired.

## Extended Data Figures

**Extended Data Figure 1.**
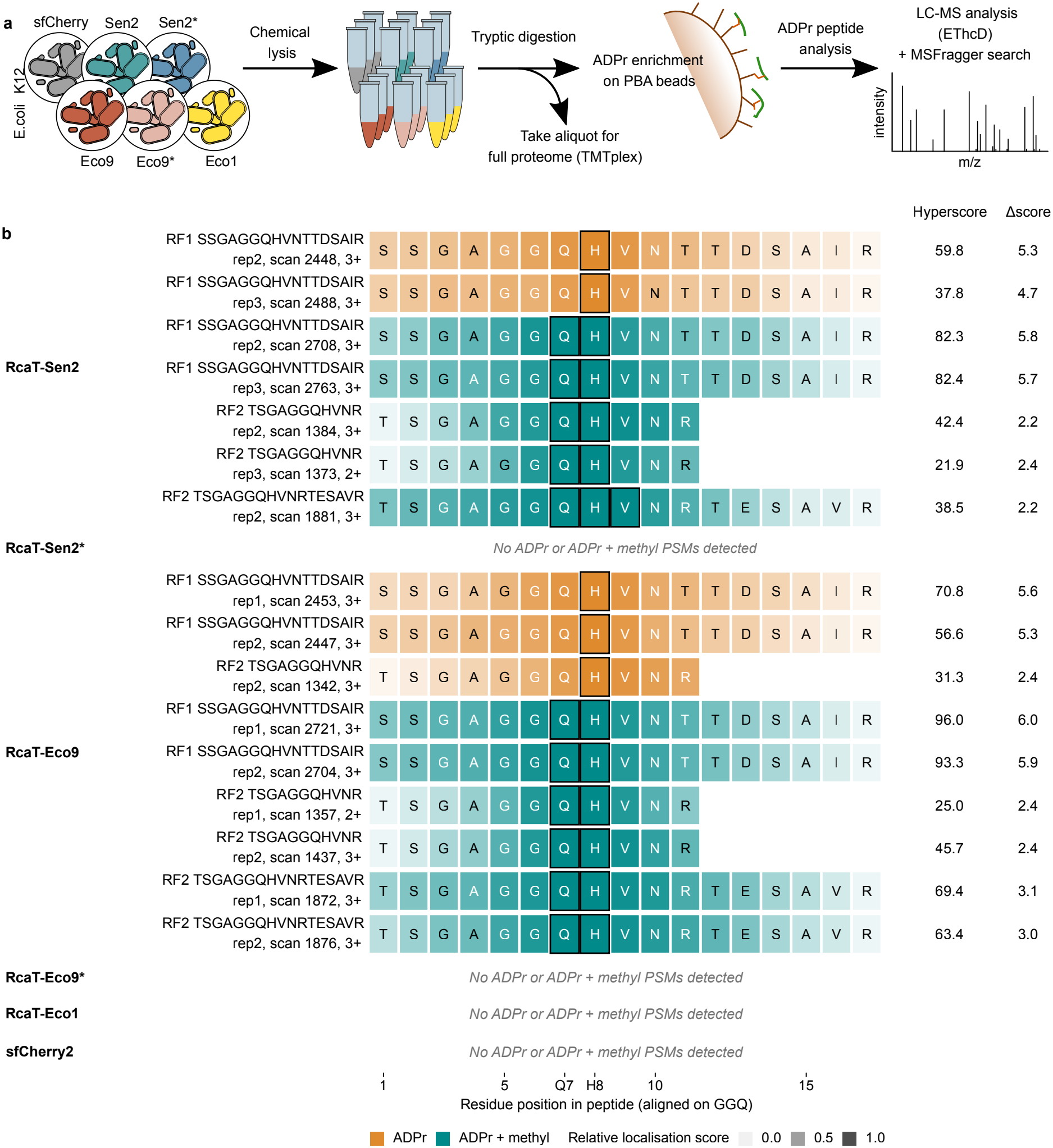
Toxic RcaT effectors ADP-ribosylate the histidine of the GGQH motif in RF1 and RF2. a, Workflow for the detection of ADP-ribosylated peptides in *E. coli*. Lysates from cells expressing RcaT effectors or sfCherry2 are digested with trypsin and incubated with phenylboronic acid (PBA)-functionalized beads to capture ADP-ribosylated peptides. The beads are then washed and the bound peptides subsequently released and analyzed by LC-MS. **b**, Site localization of ADPr on RF1 and RF2 peptides from *E. coli* expressing RcaT-Sen2, -Eco9 or -Eco1, the catalytic mutants RcaT-Sen2^E107Q^ (RcaT-Sen2*) and RcaT-Eco9^E102Q^ (RcaT-Eco9*), or sfCherry2 as a control. Data were acquired by DDA and analyzed by open modification search (Fragpipe 24). Each row is one PSM, labelled with peptide sequence, replicate, scan number and charge state. Residues are aligned on the GGQ motif. Tile color shows the modification (orange, ADPr; teal, ADPr plus methylation), and shading shows the relative localization score (0–1) at each residue (either for ADPr alone, or ADPr + methyl mass shift). Outlined residues are the assigned modification sites. Hyperscore and Δscore (the difference between the top and second-best hyperscore) are shown for each PSM. ADPr localizes to H8 in every PSM. In ADPr + methyl PSMs, the methylation localizes to Q7, the GGQ glutamine that is normally methylated^36^.

**Extended Data Figure 2.**
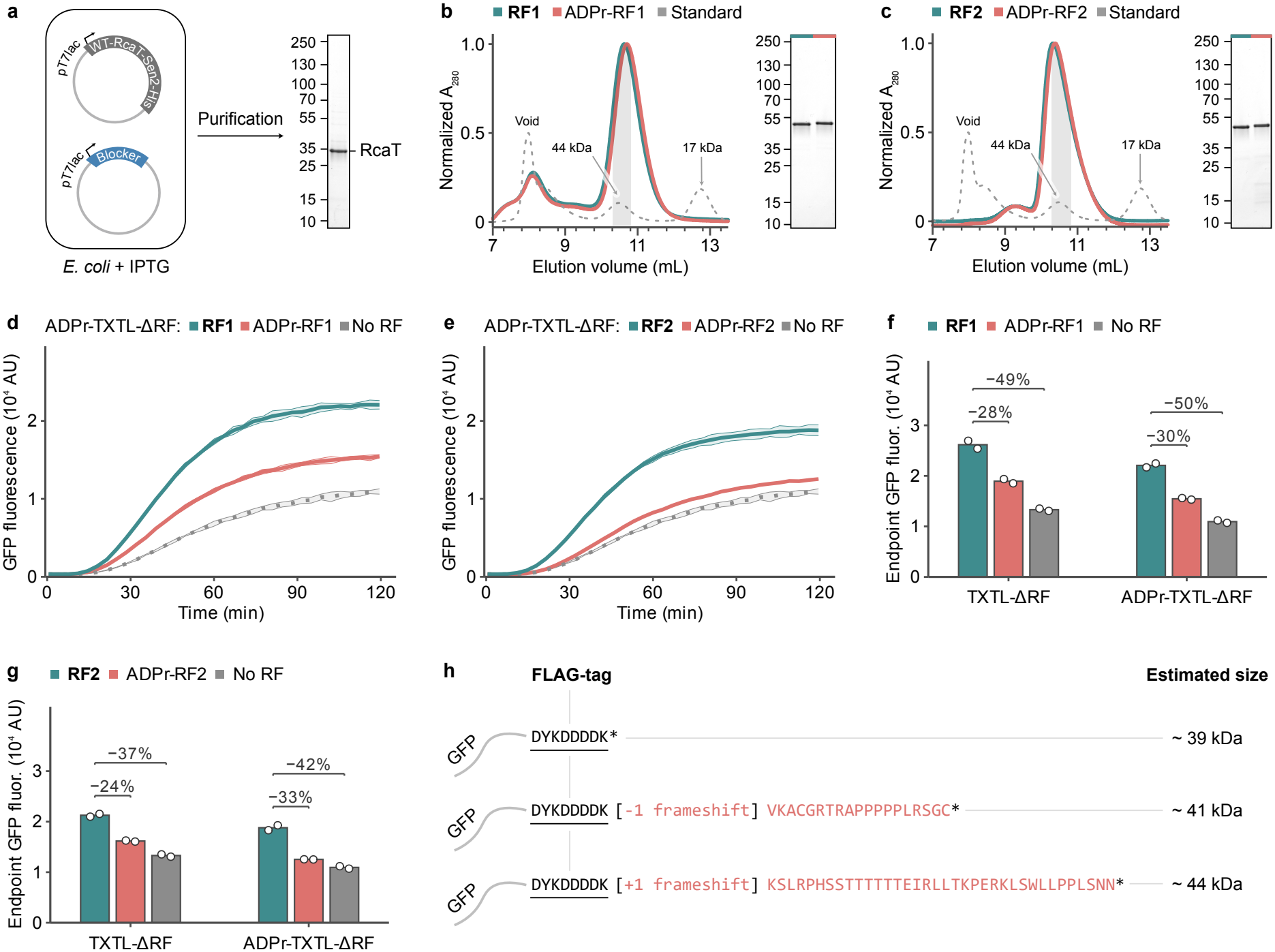
In vitro characterization of ADP-ribosylated RFs. a, Co-expression with blocker enables purification of catalytically active RcaT-Sen2. The schematic shows IPTG-induced co-expression of wildtype RcaT-Sen2-His and a potent blocker in *E. coli*, followed by purification (Methods). A representative SDS-PAGE gel following SEC is shown. **b,c,** ADP-ribosylation preserves the SEC profiles of RF1 (b) and RF2 (c). Normalized A_280_ profiles and corresponding SDS-PAGE analyses are shown for unmodified (teal) and ADP-ribosylated (red) RF1 and RF2, as well as gel filtration standard (dotted grey). **d,e,** RF ADP-ribosylation reduces GFP production in TXTL-ΔRF pre-treated with RcaT-Sen2. Data are plotted as in Fig. 2c,d and from two independent replicates. **f,g,** ADPr pre-treatment modestly enhances the inhibitory effect of ADP-ribosylated release factors compared with untreated TXTL-ΔRF. Bars show mean endpoint GFP fluorescence for RF1 (f) and RF2 (g), and circles indicate replicates. Percentages indicate reductions relative to the corresponding unmodified release factor. **h**, Frameshifting could explain the additional anti-FLAG bands in Fig. 2e. The schematic shows the predicted FLAG-tagged products and estimated molecular masses generated by canonical termination or −1 and +1 frameshifting near the stop codon; frameshift-derived extensions are shown in red.

**Extended Data Figure 3.**
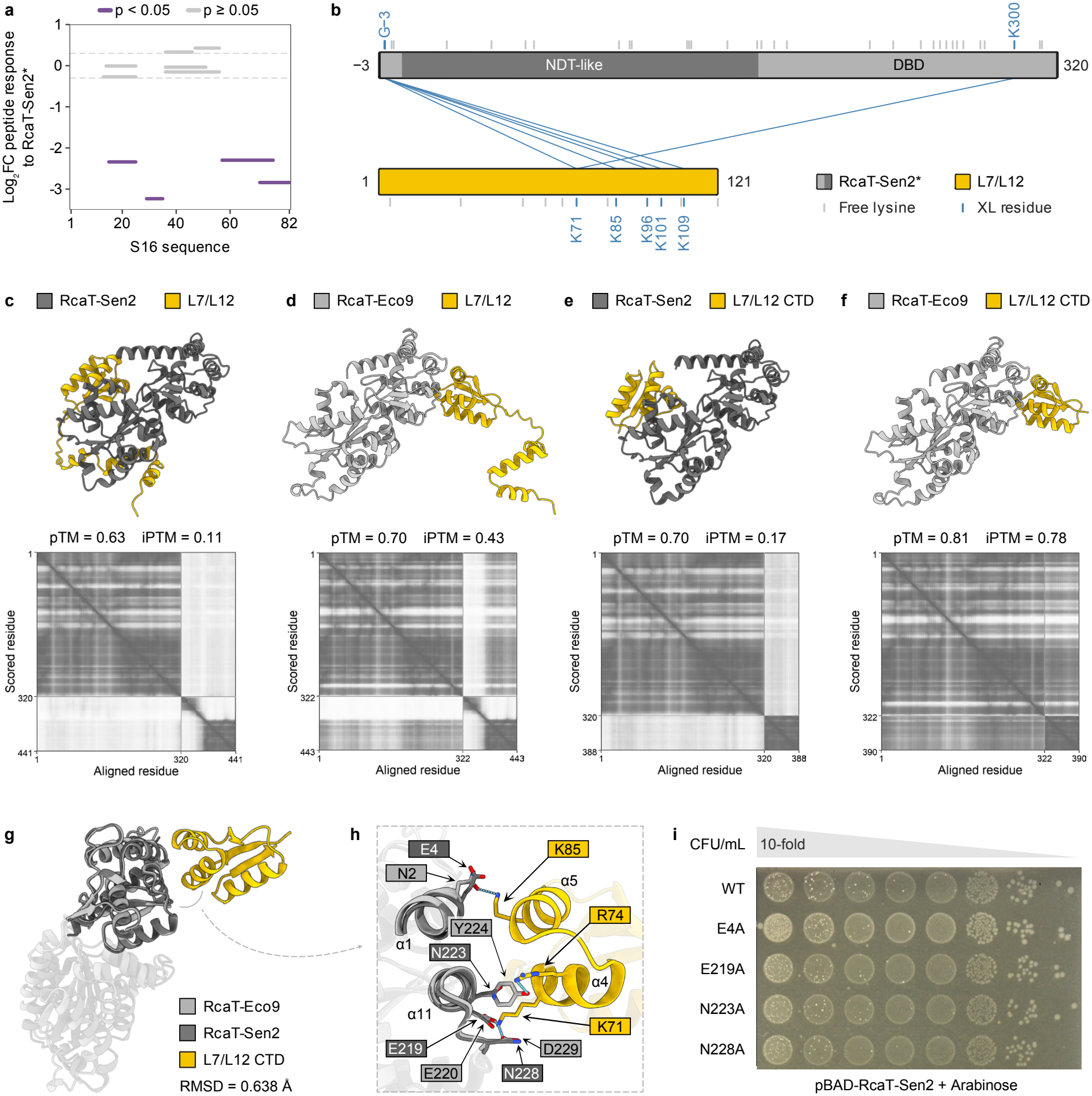
HT-PELSA and XL-MS guide construction of an RcaT–L7/L12 interaction model. a, RcaT-Sen2 stabilizes peptides across S16 rather than at one discrete site. HT-PELSA was performed and plotted as in Fig. 3d. **b,** Six XL-MS links (score > 0.75; 11 CSMs) connect catalytically inactive RcaT-Sen2* DNA-binding domain (DBD) to the L7/L12 C-terminal domain (CTD). RcaT-Sen2* includes a four-residue N-terminal TEV scar. Blue lines and ticks mark crosslinks and crosslinked residues, while light-grey ticks mark free lysines. **c– f,** AlphaFold 3 predicts full-length L7/L12 in a low-confidence complex with RcaT-Sen2 (c) and an intermediate-confidence complex with RcaT-Eco9 (**d**). Restricting L7/L12 to its CTD modestly increases confidence for RcaT-Sen2 (**e**) and strongly increases it for RcaT-Eco9 (**f**). Predicted aligned error (PAE), predicted template modelling (pTM) scores and interface predicted template modelling (ipTM) scores are shown. RcaT has the same orientation across all models. **g,** Superposition transfers L7/L12 from the high-confidence RcaT-Eco9 model onto RcaT-Sen2. The RcaT-Sen2 CTD was superposed onto the RcaT-Eco9 and L7/L12 predicted complex. The RMSD was 0.638 Å over 142 pruned atom pairs and 0.926 Å over all 148 pairs. **h,** This superposition maps candidate RcaT-Sen2 residues onto the predicted RcaT-Eco9–L7/L12 interface. Dashed cyan lines indicate putative contacts. **i,** Single alanine substitutions at the predicted protein interaction interface modestly reduce RcaT-Sen2 toxicity, with E4A producing the strongest effect. Spot assays as in Fig. 3g; representative image from three biological replicates.

**Extended Data Figure 4.**
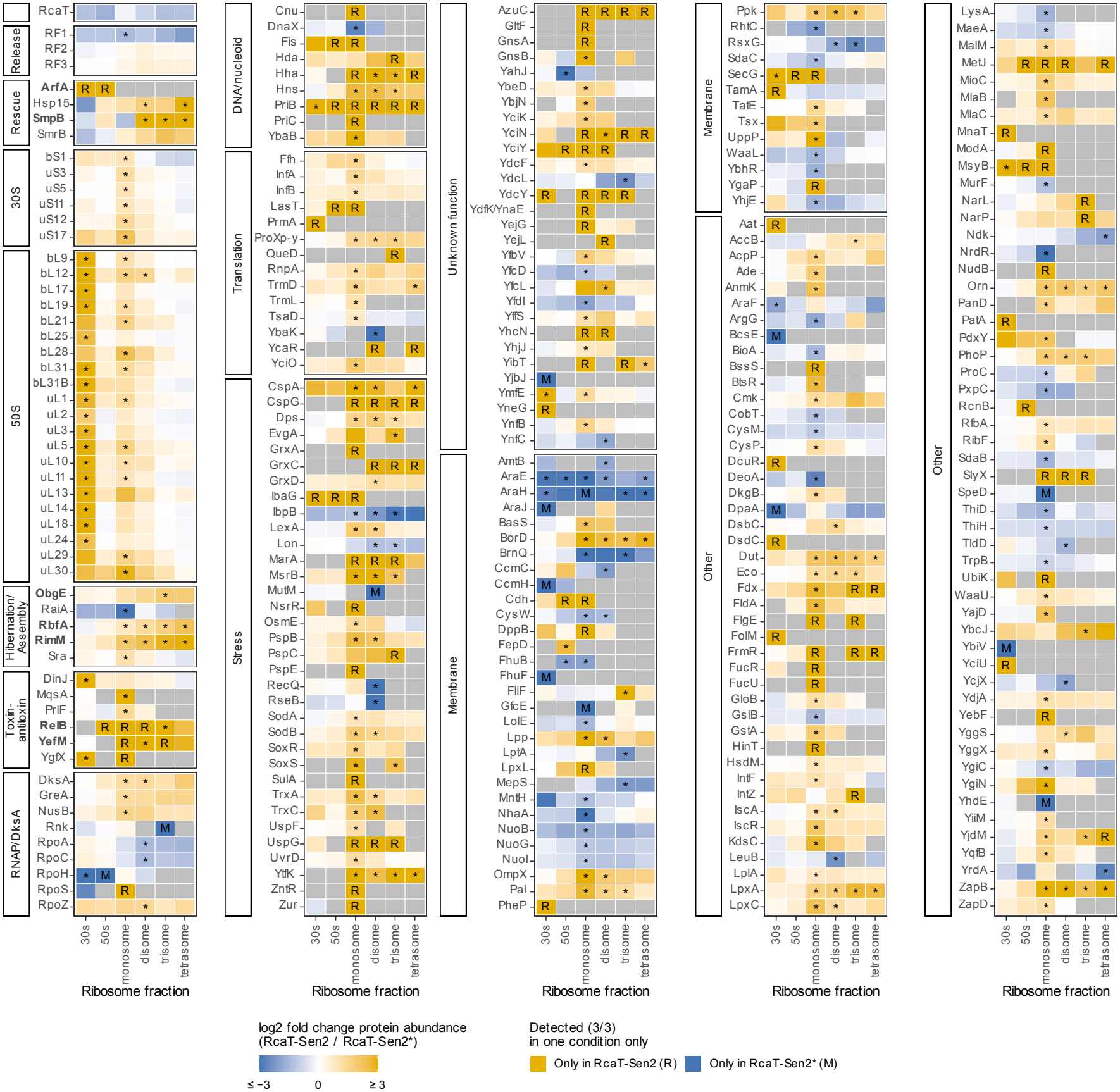
RcaT-Sen2 expression alters the protein content of polysome gradient fractions and reveals signs of ribosome stalling and illicit recycling. Heatmap of log_2_ fold change in protein abundance (RcaT-Sen2 / RcaT-Sen2*) across ribosomal fractions from polysome profiling (30S, 50S, monosome, disome, trisome and tetrasome). Expression of RcaT-Sen2 or catalytically inactive RcaT-Sen2 was induced for 10 min (*n* = 3 biological replicates per condition). Proteins significantly enriched or depleted in at least one fraction, and proteins detected in all replicates of one condition but none of the other (3/3 versus 0/3) in at least one fraction are shown. Significance was assessed per fraction by a moderated *t*-test (limma), with *P* values adjusted for multiple testing by the Benjamini–Hochberg method. * marks adjusted *P* < 0.05 and |fold change| > 1.5. The color scale is capped at log_2_ fold change ±3, and larger values are shown in the extreme color. Cells marked R (yellow) were detected only in RcaT-Sen2, and cells marked M (blue) only in RcaT-Sen2*. Grey cells were not quantified in that fraction. RcaT-Sen2 (RcaT), RF2, RF3 and SmrB are shown for reference. Proteins are grouped by curated functional categories and listed alphabetically within each group. Ribosomal proteins use the universal nomenclature.

**Extended Data Figure 5.**
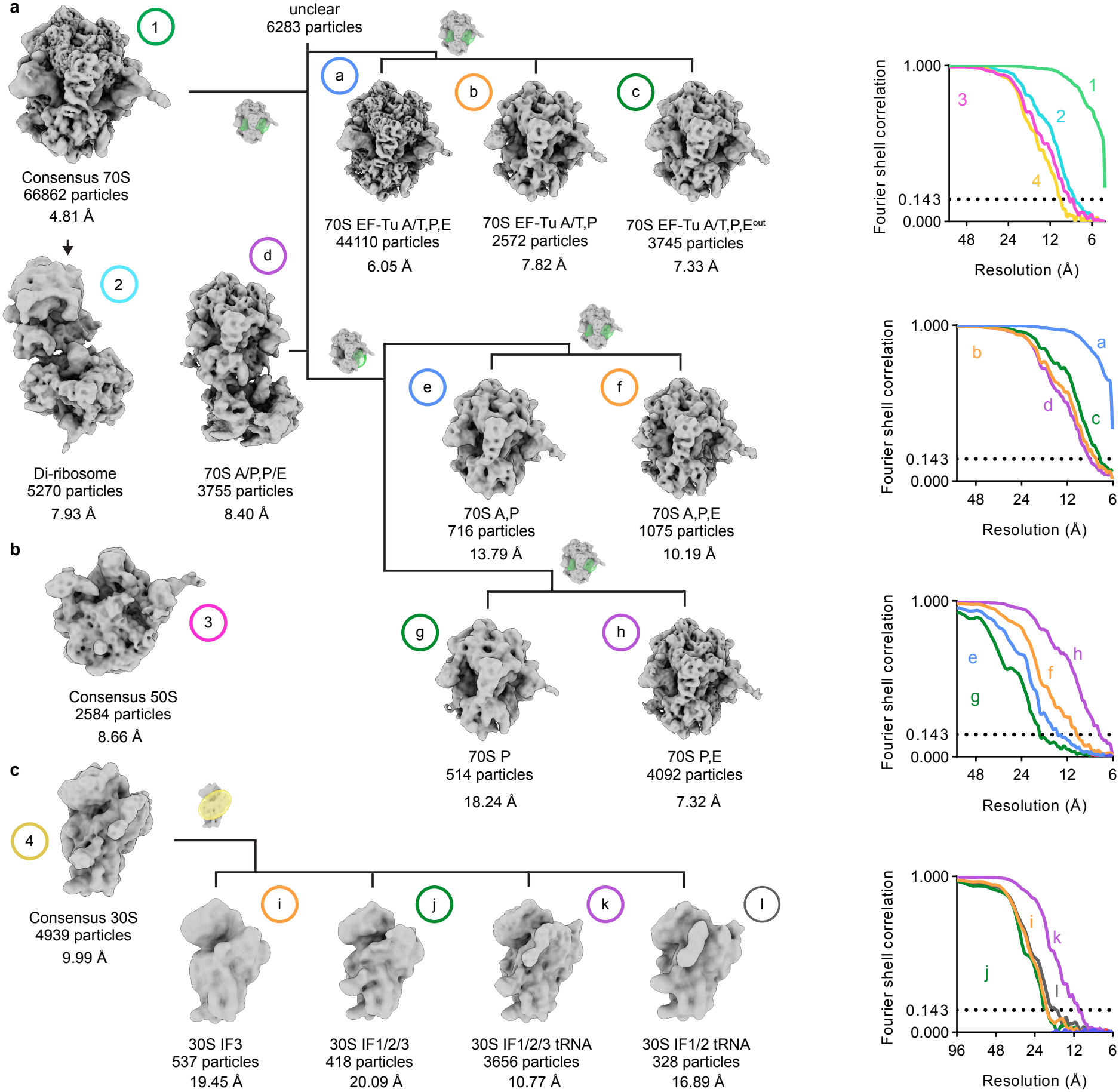
Classification of translation complexes in *E. coli* expressing RcaT-Sen2. a, Consensus reconstructions for 70S ribosomes (4.81 Å) and 70S-70S disomes (7.93 Å), and subsequent classification workflow. Local masks used at each classification step for tRNAs and elongation factors are shown in green. Masks were positioned using prior structural information and optimised by testing multiple placements and sizes. The A/P, P/E state (class d) is strongly associated with collisions, and density from the preceding ribosome is visible in the reconstruction. **b**, Consensus reconstruction of the 50S large ribosomal subunit (8.66 Å). Further classification was not successful. **c**, Consensus reconstruction for 30S small ribosomal subunit (9.99 Å) and classification workflow. Local masks are shown in yellow focused on initiation factors (IF) and tRNA. Fourier shell correlation (FSC) curves for all reconstructions are shown on the right; numbers and letters correspond to the maps in the classification trees, and dotted lines indicate the 0.143 threshold.

**Extended Data Figure 6.**
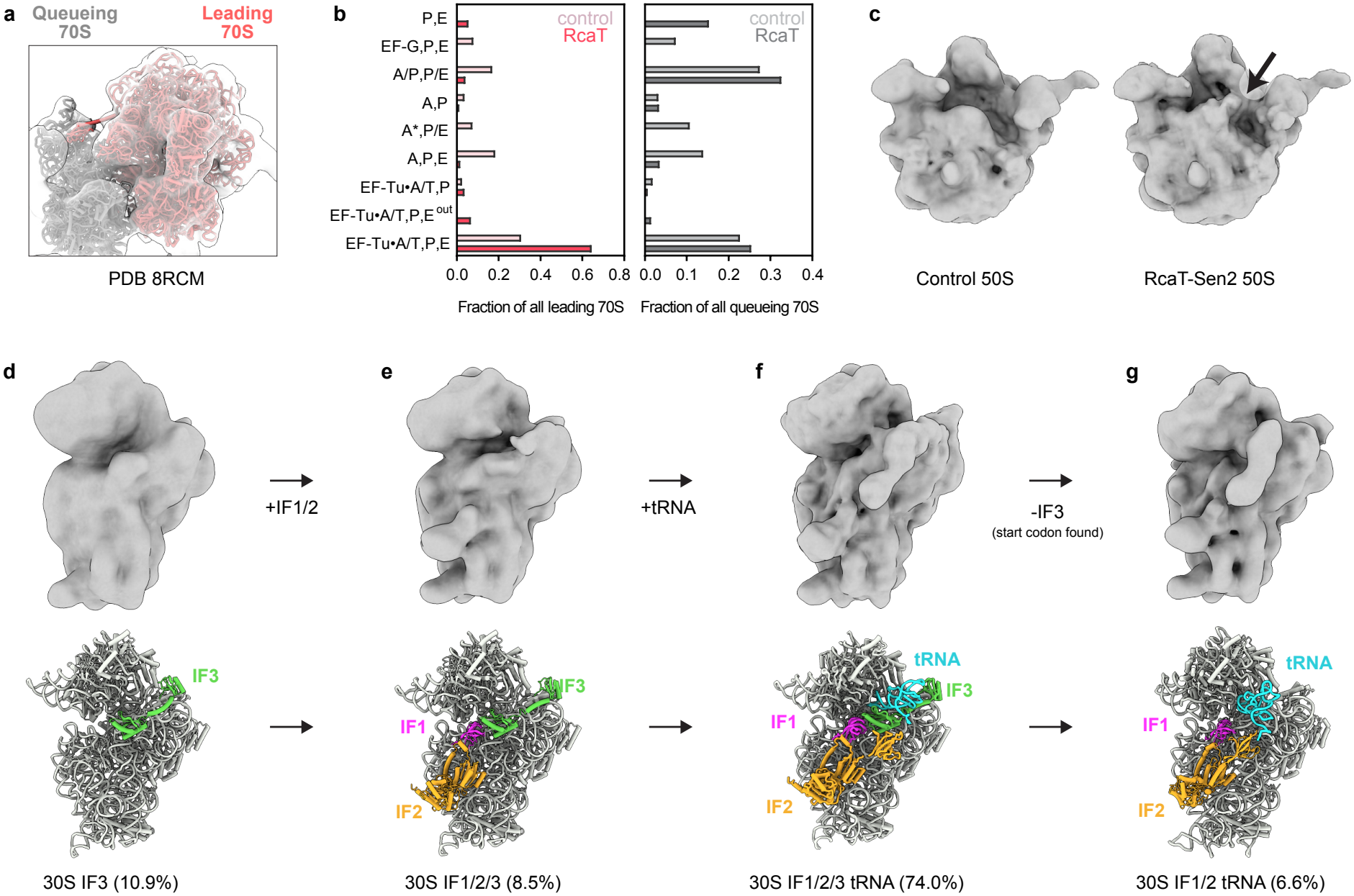
Increase in ribosome collisions and late 30S pre-initiation intermediates in RcaT-Sen2 expressing cells. a, 70S-70S ribosome pair (7.93 Å) resolved by cryo-ET of *E. coli* cells upon RcaT-Sen2 expression adopts canonical collision geometry. The queueing 70S (grey) and leading 70S (red) from the *E. coli* paused/collided di-ribosome model PDB 8RCM^42^ (cartoon) are fitted to the maps (transparent). **b,** RcaT-Sen2 expression increases abundance of the EF-Tu·A/T, P, E decoding state in the leading-ribosome compared to the no-RcaT control *E. coli* cells (light pink), whereas the queuing ribosome states remain largely similar to the control. No RF-bound termination state was detected. Leading and queuing ribosomes are red and grey, respectively; no-RcaT controls and RcaT-Sen2-expressing cells are shown in light and dark shades. **c,** 50S subunits from cells expressing RcaT-Sen2 (right) displayed additional unassigned density in the PTC compared with 50S subunits from the no-RcaT control (left). **d–g,** Maps and quantification of 30S translation initiation intermediates derived from the classification in Extended Data Fig. 5c, presented in a sequential manner. Maps (top) and models (bottom) resolve 30S-IF3 (10.9%; d), 30S-IF1/2/3 (8.5%; e), 30S-IF1/2/3-tRNA (74%; f) and 30S-IF1/2-tRNA (6.6%; g) states. IF3 departure is consistent with start-codon recognition and progression towards 50S joining. The 30S-IF1/2/3-tRNA state accounting for 74.0% of particles is consistent with accumulation of late-stage initiation intermediates before 50S joining. Models are derived from combinations of experimental structures (PDBs: 5LMQ^79^ and 6O7K^80^). IF1, IF2, IF3, and initiator tRNA are shown in magenta, orange, green and cyan, respectively.

**Extended Data Figure 7.**
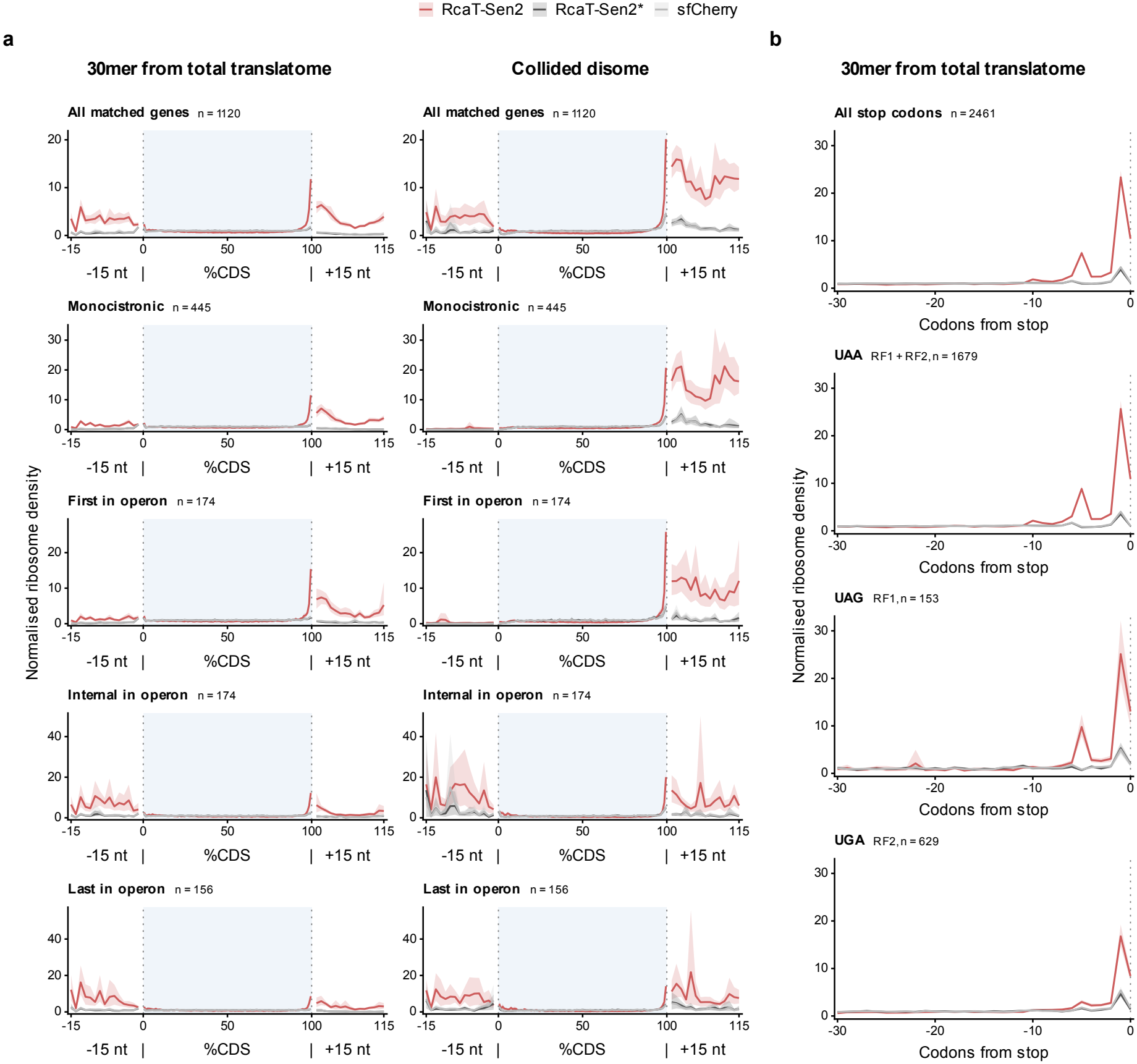
RcaT-Sen2 causes accumulation of ribosome footprints at 3’ transcript ends. Cells were grown in M9 medium supplemented with maltose and protein expression was induced for 10 min by adding 0.2% L-arabinose to cultures in the early exponential phase. P-site assigned ribosome footprint counts were first normalized to reads per million (RPM). Lines show the mean of two biological replicates and shaded bands show 95% confidence intervals (bootstrapping). **a,** Profiles of ribosome density for 30mer footprints from total translatome (left) and collided disome (right) from sucrose fractionation in *E. coli* expressing wildtype RcaT-Sen2 (red), the catalytically inactive mutant RcaT-Sen2* (dark grey) or sfCherry2 (control, light grey). Cells were grown and profiles are shown as in Fig. 4f. **b,** Normalized ribosome density over the 30 codons preceding the stop codon (position 0), for 30-nt footprints indicates ribosome accumulation at stop codons for RcaT-Sen2-expressing cells, independent of the stop codon identity. Genes were not matched between the 30mer and collided disome libraries in Fig. 4g.

**Extended Data Figure 8.**
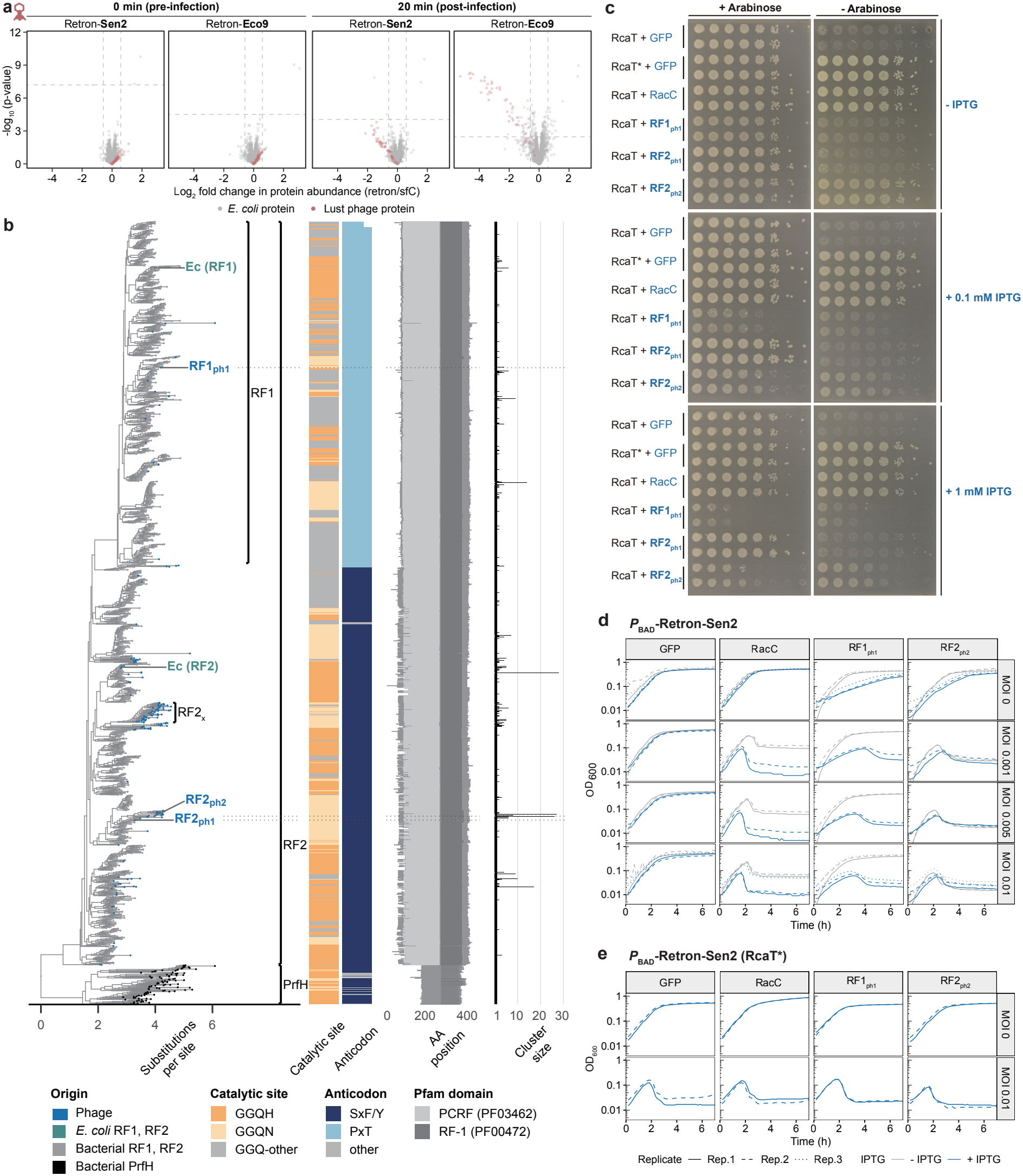
Phage RF homologues counteract Retron-Sen2 defense during phage infection. a, Proteome-wide analysis of Lust phage infection of *E. coli* carrying natively-expressed Retron-Sen2, Retron-Eco9 in comparison with sfCherry2 (control) at the same time points. Phage Lust proteins are shown in red. The detection of phage proteins at t =0 (pre-infection) is because of the inevitable low background signal in every TMT channel once a protein is detected in one. *n* = 3 biological replicates per condition, *P* values were calculated, adjusted and plotted in volcano plots as in Fig. 1a. **b,** Extended phylogenetic tree of putative phage-encoded RF homologues. Experimentally tested candidates and the *E. coli* RF1 and RF2 reference sequences are highlighted. Phage RF homologues were determined, dereplicated and shown as in Fig. 5c with additional bacterial RF sequences shown. Clades are labelled based on the MRCA of leaf sets defined in Fig. 5c. **c,** *E. coli* strains carrying *P*_BAD_-RcaT together with *P*_tac_-GFP, *P*_tac_-RacC, *P*_tac_-RF1_ph1_, *P*_tac_-RF2_ph1_ or *P*_tac_-RF2_ph2_ were serially diluted tenfold and spotted onto LB agar plates under six conditions as indicated. Two biological replicates are shown for each strain. Strains carrying the catalytically inactive RcaT variant, *P*_BAD_-RcaT*, together with *P*_tac_-GFP served as negative control. RacC, a previously reported blocker of RcaT-Sen2^16^, served as positive control. **d,e,** Growth curves of cells carrying Retron-Sen2 or its catalytically inactive derivative (RcaT*) during phage Lust infection at the indicated MOIs. Each curve represents an individual biological replicate.

## Methods

### Bacterial strains, plasmids, growth condition and spot assays

Bacteria were grown in lysogeny broth (LB; Lennox formulation) or LB agar (2%) at 37 °C unless otherwise stated. *E. coli* BW25113 was used as wild type for physiology and infection experiments; *E. coli* NEB5α was used for cloning, and *E. coli* T7 Express cells (New England Biolabs) or *E. coli* BL21(DE3) LOBSTR (Kerafast) for protein purification.

All plasmids, cloning methods, primers and synthetic DNA fragments used in this study are listed in Supplementary Table 5. In the *E. coli* RF2 expression construct, the programmed frameshift was removed by deleting the thymidine at nucleotide position 75, and the T246A substitution was introduced to reduce toxicity during RF2 overexpression^81^. All pBAD18 derivatives were constructed by Gibson cloning, adding a g10 ribosome-binding site (g10RBS) upstream of the start codon of the target gene. Plasmid pPS59 contains a potent RcaT-Sen2 blocker 33_4 that was identified as part of a separate study. Its sequence is also provided in Supplementary Table 5.

Antibiotic selection, unless stated otherwise, was performed using the following concentrations: 100 µg mL^-1^ spectinomycin, 100 µg mL^-1^ ampicillin, 50 µg mL^-1^ streptomycin, 10 µg mL^-1^ tetracycline, 50 µg mL^-1^ kanamycin.

Spot assays were performed as previously described^16^ using plates with appropriate antibiotics and inducers depending on the plasmid(s) carried by the cells. Plates were imaged after 16 h of incubation at 37 °C.

### Phage stocks and infection assays

Phage Lust^45^ was provided by M. T. Laub. Phage stocks were propagated and titrated using the double-agar overlay methods as described before^82^. For phage defense assays, overnight cultures of *E. coli* BW25113 carrying plasmids of interest were diluted 1:10,000 in LB medium containing spectinomycin and tetracycline and grown at 37 °C to an OD_600_ of 0.05. Cultures were then back-diluted to an OD_600_ of 0.005 in the presence or absence of 0.1 mM IPTG to induce expression of phage-encoded release factor homologues, and grown again to an OD_600_ of 0.05. Cells (90 µL) were transferred to 96-well plates and mixed with 10 µL of phage stock to a final MOI of 0.001, 0.005, or 0.01. Uninfected control wells were included. The plates were sealed with breathable membranes, and incubated in a BioTek Epoch 2 microplate reader with constant shaking at 37 °C for 12 h, measuring OD_600_ every 10 min. All data from plate reader assays were background-subtracted with one background value (minimum measured value across each plate and time points) and plotted over time. The area under the growth curve (AUC) was calculated as previously described^83^. Data analysis and visualization were performed in R using the dplyr and ggplot2 packages.

### Protein purification

All proteins were expressed in *E. coli* LOBSTR and purified using the four-step workflow described for RcaT-Sen2*^23^, comprising nickel–nitrilotriacetic acid (Ni-NTA) affinity chromatography, tag cleavage during dialysis, reverse Ni-NTA affinity chromatography and SEC. Protein-specific conditions are described below.

Catalytically inactive RcaT-Sen2* was expressed and purified exactly as previously described^23^. Wild-type RcaT-Sen2 and its blocker were co-overexpressed from plasmids pPS16 (streptomycin) and pPS59 (kanamycin), respectively. Wild-type RcaT-Sen2 was purified using the same protocol and eluted separately from the blocker (Extended Data Fig. 2a). For the *in vitro* ADP-ribosylation assay, both variants were prepared as 10 μM stocks in RcaT buffer (20 mM Bis-Tris and 500 mM NaCl, pH 6.6). For cross-linking, RcaT-Sen2* was exchanged into XL-MS buffer (10 mM sodium phosphate and 100 mM NaCl, pH 7.6) and concentrated to 45 μM.

RF1 was expressed from pPS103 with a C-terminal His tag cleavable by tobacco etch virus (TEV) protease. A 1 L culture was grown with shaking in ampicillin-supplemented LB at 37 °C to an OD_600_ of 0.6, then cooled to 18 °C and induced with 0.3 mM IPTG for 18 h. The lysis, wash, elution and dialysis buffers contained 50 mM sodium phosphate and 300 mM NaCl, pH 7.5, with 10, 25, 250 and 0 mM imidazole, respectively. RF1 was stored in RF buffer (20 mM HEPES and 100 mM potassium glutamate, pH 7.6). Its concentration was determined from absorbance at 280 nm using the RF1-specific extinction coefficient and adjusted to 25 μM.

RF2 was expressed from pETM11-SUMO3-RF2^T246A^ under the same conditions as RF1, with kanamycin in place of ampicillin. The same buffers were used, and the N-terminally His-tagged SUMO fusion was cleaved with sentrin-specific protease 2 (SENP2). RF2 concentration was determined using the RF2-specific extinction coefficient and adjusted to 25 μM.

L7/L12 was expressed from pETM11-SUMO3-L7/L12 and purified as described for RF2. The protein was stored in XL-MS buffer. Its concentration was determined from the differential refractive-index signal and stock concentration was adjusted to 135 μM. The measurements were performed on a high-performance liquid chromatography (HPLC) system (Agilent Technologies) equipped with a miniDAWN multi-angle light-scattering detector and an Optilab differential refractive-index detector (both Wyatt Technology).

### In vitro ADP-ribosylation assay

For ADP-ribosylation assays, RF1 or RF2 was added to a final concentration of 1 μM, and wildtype RcaT-Sen2 or RcaT-Sen2* was added to 0.3 μM. Reactions were initiated by adding NAD⁺ to 1 mM from a 50 mM stock solution prepared in water. Where a protein component was omitted, it was replaced with an equivalent volume of the corresponding protein storage buffer. Reactions were adjusted to 25 μL with RF buffer, and incubated for 20 min at room temperature. ADP-ribosylation was detected by anti-ADPr immunoblotting as previously described^23^, using a rabbit monoclonal anti-poly/mono-ADP-ribose antibody (Cell Signaling Technology, cat. no. 89190, clone D9P7Z; overnight incubation at 4°C) as the primary antibody and an HRP-linked goat anti-rabbit IgG antibody (Cell Signaling Technology, cat. no. 7074; 1 h incubation at room temperature) as the secondary antibody.

For use in TXTL assays, RF1 and RF2 were ADP-ribosylated with wildtype RcaT-Sen2 as described above and separated from RcaT-Sen2 by SEC (Extended Data Fig. 2b,c).

### Cell-free transcription–translation (TXTL) assay

TXTL reactions were performed using the PURExpress ΔRF123 Kit (New England Biolabs) in a final volume of 10 μL. Reactions were assembled on ice using Solutions A and B and the supplied RF3 according to the manufacturer’s instructions. Unmodified or ADP-ribosylated RF1 or RF2 was added to a final concentration of 0.25 μM. In control reactions lacking an added RF, an equivalent volume of RF buffer was added instead. Finally, 75 ng of a pETM11-derived plasmid encoding UAA-terminated His-SUMO3eGFP-FLAG was added from a 250 ng/μL stock. Reactions were incubated at 37 °C for 2 h in CELLSTAR 384-well black, flat-bottom, tissue-culture-treated polystyrene plates (Greiner Bio-One). GFP fluorescence was measured every 3.5 min using excitation and emission wavelengths of 485 and 528 nm, respectively, at a fixed detector gain on a Synergy H1 microplate reader (Agilent Technologies). Each reaction was measured in two technical replicate wells.

To account for residual RF2 activity in the ΔRF123 system, Solutions A and B and RF3 were pre-incubated for 20 min at room temperature with 1 mM NAD⁺ and either 0.3 μM wildtype RcaT-Sen2, 0.3 μM RcaT-Sen2* or an equivalent volume of RcaT buffer. RF and template DNA were then added, and the reactions were incubated and monitored as described above. RcaT-Sen2 was neither quenched nor removed after pretreatment.

### Peptidyl-tRNA mobility shift assay

Peptidyl-tRNA accumulation was assessed using TXTL reactions containing unmodified or ADP-ribosylated RF1 or RF2, assembled without RcaT-Sen2 pre-treatment as described above. Following incubation, each 10 μL reaction was divided into two equal portions. One portion was treated with RNase A at a final concentration of 7.3 μM from a 73 μM stock solution prepared in water, whereas the other received an equivalent volume of water. Samples were incubated on ice for 1 h, followed by denaturation with 4× Laemmli sample buffer (Bio-Rad) supplemented with 40 mM tris(2-carboxyethyl)phosphine hydrochloride (TCEP) and no heating. Samples were resolved by SDS–PAGE, transferred to PVDF membranes and western blot was performed as described above, using an anti-FLAG mouse monoclonal antibody (Sigma-Aldrich, cat. no. F3165, clone M2; 1 h incubation at room temperature), and an Amersham ECL HRP-linked sheep anti-mouse IgG as secondary antibody (Cytiva, cat. no. NA931; 1 h incubation at room temperature).

### Ribosome co-sedimentation assay

*E. coli* BW25113 carrying plasmids of interest were grown at 37 °C with orbital shaking to OD_600_ ≈0.6. Protein expression was induced with 0.2% L-arabinose, and cultures were incubated for a further 3 h at 37 °C, before cells were harvested by centrifugation at 4,000 × *g* for 10 min at 4°C. Cell pellets were washed in 20 mL of cold PBS at 4°C, centrifuged again and resuspended at 40 OD_600_ units mL^-1^ in buffer A (20 mM HEPES-NaOH, 100 mM NH_4_Cl, 10 mM MgCl_2_, 1 mM DTT, pH 7.5) supplemented with cOmplete EDTA-free protease inhibitor (Roche), 20 µg mL^-1^ DNase I (Sigma-Aldrich), 1 U mL^-1^ SUPERase In RNase inhibitor (Invitrogen), 50 µg mL^-1^ lysozyme (Sigma-Aldrich). Cell suspensions were lysed using a C3 Emusiflex at ∼15,000 psi, with each sample cycled for 3 min. Lysates were clarified by centrifugation at 30,000 × *g* for 30 min at 4°C to remove insoluble material and then incubated with 100 µM puromycin for 30 min at room temperature. Lysates were layered onto an equal volume of buffer A supplemented with 32% sucrose and ultracentrifuged at 100,000 × *g* for 16 h. Ribosome pellets were washed with 20 mL of buffer A, then ultracentrifuged again (100,000 × *g*, 1 h, 4°C), and washed once more as above. Pellets were carefully resuspended in 1 mL of buffer A and centrifuged at 20,000 × *g* for 20 min at 4°C to remove aggregates. Supernatants were transferred to clean tubes. To enrich RcaT-Sen2*-His from the isolated ribosome fraction on Ni-NTA, 200 µL of Ni-NTA bead suspension, pre-equilibrated in buffer A supplemented with 10 mM imidazole, was added to isolated ribosome fractions. Samples were incubated overnight at 4°C with rotation. Beads were pelleted by centrifugation at 400 × *g* for 1 min at 4°C, then washed once in 500 µL of buffer A supplemented with 10 mM imidazole. Complete elution of Ni-NTA-bound proteins was achieved by incubating with 100 µL of buffer A supplemented with 1 M imidazole at 4°C for 1 h with rotation, followed by addition of 100 µL of 4× Laemmli sample buffer (Bio-Rad) and heating at 100°C.

Co-sedimentation of RcaT-Sen2*-His or controls with isolated ribosomes, before and after Ni-NTA enrichment, was assessed by SDS-PAGE and western blotting as described previously^83^, using a primary anti-His antibody (Bio-Rad, cat. no. MCA1396GA, clone AD1.1.10; overnight incubation at 4°C) and Amersham ECL HRP-linked sheep anti-mouse IgG as secondary antibody (Cytiva, cat. no. NA931; 1 h incubation at room temperature).

### Preparation of samples for polysome profiling/Ribo-Seq

Overnight cultures of *E. coli* BW25113 carrying pBAD18-kan plasmids of interest, grown in M9 minimal medium with 0.4% glucose, 0.1% casamino acids and kanamycin (30 µg mL^-1^), were washed twice in the same medium with 0.2% maltose in place of glucose (M9 maltose) and diluted 1:100 into 100 mL M9 maltose. Cells were grown at 37 °C to OD_600_ ≈ 0.3, induced with 0.2% L-arabinose for 10 min, and harvested at OD_600_ ≈ 0.4 by rapid filtration onto a 0.2 µm nitrocellulose membrane. Cells were scraped from the membrane, frozen in liquid nitrogen and lysed by cryomilling (2 min, 30 Hz) in 50 mM HEPES-KOH pH 7.5, 100 mM KCl, 10 mM MgCl₂, 5 mM CaCl₂, 0.4% Triton X-100, 0.1% Nonidet P40 Substitute, 1 mM DTT, 1 mM chloramphenicol, 1x cOmplete EDTA free protease inhibitor cocktail (Roche) and DNase I. Harvesting for cryo-ET is described below.

### Polysome profiling

Polysome profiling and fractionation were performed as previously described^84^. Briefly, 200 μg of clarified lysates were loaded onto 5-45% sucrose gradients prepared in gradient buffer (50 mM HEPES-KOH, pH 7.5, 100 mM KCl, 10 mM MgCl₂, 1 mM chloramphenicol, 1x cOmplete EDTA free protease inhibitor cocktail). Gradients were centrifuged at 35,000 rpm for 2.5h at 4°C and fractionated using a Gradient Station (BioComp). Fractions were snap frozen in liquid nitrogen. For proteomics analysis, specific fractions were digested with a modified SP3 protocol^85,86^ with trypsin in 50 mM TEAB, pH 8.5, overnight at room temperature. Peptides were desalted on an Oasis HLB µElution plate (Waters) according to the manufacturer’s instructions and dried by vacuum centrifugation.

### Ribo-seq: monosome and collided-disome footprints

Lysates were digested with micrococcal nuclease for 10 min at 25 °C, quenched with 6 mM EGTA and clarified (20,000 × g, 10 min, 4 °C). For the total translatome (30mer) libraries, ribosomes were pelleted through a 30% sucrose cushion in gradient buffer (100,000 × g, 1 h, 4 °C) and resuspended in 10 mM Tris pH 7.0. For collided-disome libraries, clarified lysate was separated on a 5–45% sucrose gradient as above (3 h) and disome fractions were collected directly. RNA was extracted by acid phenol–chloroform^84^, precipitated with isopropanol, sodium acetate pH 5.5 and GlycoBlue, and resuspended in 10 mM Tris pH 7.0. Footprints were resolved on a 15% TBE-urea gel, and slices of 15–45 nt (monosomes) and 50–85 nt (disomes) were excised and the RNA recovered and precipitated as above.

### Ribosome profiling library preparation and sequencing

Libraries were prepared as described before^87^. Briefly, footprints were 3′-dephosphorylated with T4 polynucleotide kinase (PNK) and ligated for 2 h at 22 °C to a biotinylated 3′ adapter using truncated T4 RNA ligase 2 in 10% PEG8000. Excess adapter was digested with RecJf exonuclease and 5′-deadenylase, and adapter-ligated footprints were captured on MyOne Streptavidin C1 magnetic beads. Captured footprints were 5′-phosphorylated with T4 PNK and ligated to a 5′ adapter using T4 RNA ligase 1 in 25% PEG8000. Both adapters carry random sequences that serve as unique molecular identifiers (10 nt at the 5′ end, 5 nt at the 3′ end). Reverse transcription was performed with SuperScript IV (30 min, 50 °C), and the cDNA was amplified by PCR (up to nine cycles) using illumina compatible indexed P5 and P7 amplification primers. Libraries were purified on a 6% TBE polyacrylamide gel, recovered by gel extraction and isopropanol precipitation, and sequenced on an Illumina NextSeq 2000. Oligonucleotide sequences are given in Supplementary Table 5.

### Ribo-seq data processing

Reads were 3′-adapter trimmed with Cutadapt (v5.2; quality cutoff 20, NextSeq-specific trimming, untrimmed reads discarded), and UMIs were clipped and appended to the read name with UMI-tools (v1.1.6). Reads were filtered by length, retaining 15–45 nt for monosome libraries and 46–85 nt for collided-disome libraries. rRNA-derived reads were removed by alignment to the *E. coli* BW25113 non-coding RNA reference (ASM75055v1) with Bowtie2 (v2.5.5). Remaining reads were aligned with STAR (v2.7.10b) to condition-specific references, each comprising the BW25113 genome (ASM75055v1) with the sequence of the corresponding expression plasmid (RcaT-Sen2, RcaT-Sen2* or sfCherry2) appended as an additional FASTA record, allowing up to 20 reported loci per read and a minimum intron length of 5 nt. Alignments were coordinate-sorted and indexed with SAMtools (v1.24) and deduplicated by UMI with UMICollapse. P-sites were assigned with custom scripts adapted from previously published scripts^88^, using a fixed 15-nt offset from the footprint 3′ end, and assigned positions were mapped to the condition-specific GFF3 annotation. Positional counts were exported in HDF5 format for analysis with RiboSeqTools. For analyses including CDS-flanking regions, strand-specific P-site counts were generated genome-wide from the deduplicated alignments, with multimapping reads allocated fractionally at weight 1/NH, where NH is the number of reported alignments per read.

### Metagene analysis

Metagene profiles were generated with custom scripts following the normalisation approach of the R package RiboSeqTools (https://github.com/ilia-kats/RiboSeqTools). Genes were retained if their mean coverage across the coding sequence (CDS) was at least 0.1 assigned counts per codon in both biological replicates of each condition. P-site counts were normalised to reads per million and then, separately for each sample and footprint fraction, divided by the mean footprint density across the CDS of the corresponding gene; this was done before CDS rescaling or extraction of stop-codon-aligned windows. Metagene profiles are the position-wise arithmetic mean of the normalised gene profiles, giving each gene equal weight. The two biological replicates were averaged for display, and shading shows the 95% bootstrap confidence interval across genes.

Whole-CDS profiles include the 15 nt upstream of the start codon and 15 nt downstream of the stop codon at single-nucleotide resolution, with the CDS represented by 100 relative position bins. Monosome and collided-disome fractions were compared over the intersection of their qualifying gene sets, for all matched genes and for subsets classified by RegulonDB operon annotations^89^ as monocistronic or as the first, internal or last gene of a polycistronic operon. Stop-codon-aligned profiles were generated separately for each footprint fraction from the 30 codons preceding the annotated stop codon (position 0), at single-codon resolution, for all canonical stop codons combined and separately for genes terminating in UAA, UAG or UGA.

### Plotting fractionation profiles for polysome profiling and Ribo-seq

Polysome profile analysis. A260 profiles were analysed in R following the QuAPPro approach^90^. Each trace was aligned on its 70S peak and resampled to a 0.01 mm grid. Area borders were placed at the local minima between the 30S, 50S, 70S, disome and trisome peaks, and the profile ended at the minimum after the tetrasome. RcaT-Sen2 profiles showed no minimum after the tetrasome, so their end was fixed at 22.4 mm from the 70S peak: the median tetrasome position plus half the median trisome–tetrasome spacing. For each trace, a straight baseline was subtracted: the highest line lying at or below the trace across the quantified region, constrained to a slope ≤ 0. Peak areas were calculated as the sum of baseline-subtracted A260 values between borders. Polysomes were defined as disomes to tetrasomes. Areas were expressed as fractions of the total area (30S to tetrasome), or as polysome/70S (P/M) and 50S/30S ratios. For display, each trace was scaled to the same total area. Ribo-seq (+MNase) profiles were baseline-corrected in the same way and expressed as a percentage Each area metric was compared between strains (*n* = 3 biological replicates) with a linear model that included replicate set as a blocking factor (metric ∼ strain + replicate), testing RcaT-Sen2 against sfC and against RcaT-Sen2*. P values were corrected for these two comparisons per metric with the Holm method, and fold changes are the ratio of mean values (RcaT-Sen2/control) see Supplementary Table 3. For display, each trace was scaled to the same total area. Ribo-seq (+MNase) profiles (*n* = 2 biological replicates) were baseline-corrected in the same way and expressed as a percentage of the 70S peak.

### Sample preparation and data acquisition for Cryo-ET

Three cultures expressing RcaT-Sen2 from pBAD18 in M9 maltose were prepared as described above for polysome profiling and ribo-seq. After 10 minutes of arabinose induction, 333 µL from each culture were pooled to obtain a sample representative of the cultures used for both previous analyses. The cells were gently mixed by inversion and concentrated by centrifugation at 5,000 × g for 1 minute at 37 °C in a benchtop centrifuge. The sample was resuspended in the same medium to an OD_600_ of approximately 32, and 3.5 µL of the suspension was quickly applied to plasma-cleaned (Fischione M170) 200 mesh carbon-coated copper R1/4 cryo-EM grids (Quantifoil Micro Tools) and rapidly vitrified with a GP1 plunge freezing device (Leica Microsystems, 37 °C, 40% humidity). One grid was frozen 14 minutes post-induction, and one was frozen at 15 minutes post-induction. From these samples, lamellae were milled to 160 nm thickness at 12° milling angle with an Aquilos dual-beam electron microscope (Thermo Fisher Scientific) using autoTEM^91^. These were prepared with gallium ions, in a stepwise manner, and using currents gradually reducing from 1 nA (for rough milling) to 50 pA (for final polishing). Platinum was deposited before (sputtered and organometallic platinum) and after (sputtered only^92,93^) milling.

Tilt series were collected on a Titan Krios G4 operated at 300 kV, equipped with a SelectrisX energy filter and a Falcon4i camera (Thermo Fisher Scientific), using SerialEM^94^ and PACEtomo^95^. Tomograms were collected from -66° to +48° at 3° increment and -12° pretilt using the dose-symmetric tilt scheme and the following parameters: total fluence 116 e^-^/Å^2^, pixel size 2.39 Å, defocus range -2.5 to -5 μm, nominal magnification 53,000x. In summary, 112 tilt series (later reduced to 55 high-quality tilt series) were collected on 13 cryo-focused ion beam milled lamellae of *E. coli* cells expressing RcaT-Sen2. All cryo-ET data collection details and subtomogram averaging statistics can be found in Supplementary Table 4.

### Tilt series processing, particle picking, and subtomogram analysis for Cryo-ET

Tilt series, collected in EER format, were converted to tif using RELION 4.0^96^. Tilt series were next motion- and CTF-corrected in WarpTools^97^, aligned with AreTomo2^98^, and reimported into WarpTools for tomogram reconstruction. Tomograms were reconstructed at 10 Å per pixel (Å/px) for visualization and particle picking. For visualization, the Easymode^99^ implementation of *IsoNet2*^100^ was used to denoise and missing-wedge-correct tomograms.

*Mycoplasma pneumoniae* 70S, 50S, and 30S references derived from our previous work^101^ provided initial references for template matching using pytom-match-pick^102^. Particles were extracted, classified, and refined in RELION 4.0 at 5 Å/px. Next, M-refinement^103^ was performed, in multi-species mode (70S, 50S, and 30S at 2.39 Å/px), such that tomogram quality would be improved^104^. 10 Å/px tomograms were reconstructed again, and all tomograms were inspected visually. Poorly aligned tomograms and associated particles were manually removed from the dataset: this resulted in a final list of 55 tomograms. Then, data-derived *E. coli* references were used for a new round of template matching with pytom-match-pick. Lamella masks created using slabify^105^, plus custom masks that excluded the positions of already picked particles, were utilized to prevent false positives and maximize annotation coverage. Next, classification and refinement were performed in RELION 4.0^96^, the positions of additional 70S, 50S and 30S particles were determined, and these were combined with previously determined particle coordinates. Duplicates were removed in RELION 4.0 (overlap criterion: <100 Å). Quality control classifications were performed using incorrect references, and particle picks were inspected manually, each as a means to remove false positives.

Finally, consensus averages of the 70S, 50S, and 30S were re-imported into M (via WarpTools) at 3 Å/px, warp metadata were reverted to the original versions, and final refinements were performed in 6 rounds: two rounds with image warp (2×2) and pose refinement, two rounds with image warp (2×2) and pose refinement plus volume warp (2×2×2×8), one round with image warp (2×2), pose refinement, volume warp (2×2×2×8), and exhaustive CTF refinement, and one round with image warp (2×2), pose refinement, volume warp (2×2×2×8), and default CTF refinement. This procedure generated consensus averages at 4.81 Å global resolution (FSC 0.143) for the 70S (66,862 particles), 8.66 Å for the 50S (2,584 particles), and 9.99 Å for the 30S (4,939 particles).

Extensive classification was performed at 5 Å/px in RELION 4.0 using subtomograms from each of the three consensus reconstructions, as detailed in Extended Data Fig. 5. Classification was performed without alignments, restricting the resolution of the RELION expectation step to a maximum of 20 Å, and (generally) with soft-edged spherical or ellipsoid masks around regions of interest. Classification of the 50S was unsuccessful, but many classes were derived from 70S and 30S complexes. To reduce variance, classification was performed in triplicate, the middle or most consistent number of particles was selected, and output classes were subjected to additional classifications following a round of local refinement

(with a spherical mask) as quality control for misclassification. Finally, assigned classes were re-imported into M (via WarpTools) at 3 Å/px for a final round of pose refinements and resolution calculation. Mapping of complexes into tomograms (Fig. 4c) was performed with the ChimeraX plugin ArtiaX^106,107^.

### Geometric analysis of ribosomes in cryo-ET data

Nearest-neighbor distances were measured using a custom script (available at https://github.com/jmdobbs/cell_analysis_scripts). Briefly, the positions of mRNA entry and exit sites were determined manually in the reconstructed average, and particle coordinates were transformed such that the nearest links between 70S entry and exit sites could be determined. A cutoff range (here: 42 Å to 80 Å) for these distances was utilized to map presumptive polysome chains. A range, rather than a single cutoff value (as is typically used), was important in this work due to the appearance of a peak corresponding to 100S ribosome dimers^108^ at approximately 40 Å (Fig. 4d): these 100S dimers are not components of canonical polysomes, and need to be distinguished from such. This script also allowed the quantification of (presumptive) polysome chain lengths and selections of ribosomes at specific indices in the polysome chain for analysis of 70S states (Extended Data Fig. 6c). Once selected, their associated molecular states (classification described above) were mapped to these ribosomes using starparser^109^. RcaT-Sen2-expressing cells were compared to BW25113 *E. coli* under control conditions, which were prepared, imaged, and analyzed in a similar fashion in our previous work^101^. Our method of determining which ribosomes are polysomes, and which are not, is conservative and based only on nearest-neighbour geometry; the flexible mRNA transcript cannot be reliably annotated, and our method is not capable of detecting polysomes in which ribosomes are spatially separated on mRNA. Thus, this calculation substantially underrepresents the true number of polysomes in cells.

### Cell pellets for expression proteomics and detection of ADP-ribosylated substrates

For both RcaT overexpression and phage infection experiments, *E. coli* BW25113 carrying plasmids of interest were grown in LB supplemented with antibiotics at 37 °C with vigorous shaking (180 rpm) until sample collection. Samples were rapidly pelleted, washed and snap-frozen in liquid nitrogen and stored at −80 °C. For RcaT overexpression, cultures were grown to OD_600_ ≈ 0.6, protein expression was induced with 0.2% L-arabinose for a further 30 min, and growth was arrested by placing flasks on ice for 10 min. Cells were harvested at 4,000 × *g*, 4 °C, resuspended in 1 mL cold PBS, transferred to 1.5 mL microcentrifuge tubes and pelleted again (20,000 × *g*, 4 °C, 1 min). For phage infection, overnight cultures were diluted 1:1,000 in 120 mL LB additionally containing 10 mM MgCl_2_ and 5 mM CaCl_2_ and grown to OD_600_ ≈ 0.5. A 50 mL pre-infection sample (0 min) was transferred on ice into a Falcon tube containing 500 µL of 1 M sodium citrate. The remaining culture was infected with phage at a multiplicity of infection (MOI) of 5 and incubated at 37 °C with shaking, and a second 50 mL sample was taken 20 min post-infection and mixed with sodium citrate on ice as for the 0 min sample. Cells from both time points were immediately pelleted (4,000 × *g*, 4 °C, 5 min), resuspended in 1 mL cold PBS + 10 mM sodium citrate, transferred to 1.5 mL microcentrifuge tubes, pelleted again (18,000 × *g*, 4 °C, 1 min) and supernatant was removed.

### Peptide preparation for full-proteome and ADPr-peptide analysis

Samples were prepared and TMT-labelled for whole-proteome analysis as previously described^31^. For ADPr-peptide enrichment, dried peptides were resuspended in 50 mM carbonate buffer, pH 10.5, in 50% ACN (glycopeptide enrichment buffer) and incubated with phenylboronic acid-functionalized silica beads (Bondesil-PBA 40 µm, Agilent) for 1 h at room temperature in tubes or 96-well plates. The bead mixtures were transferred to a MultiScreen HTS-HV 0.45 µm 96-well filter plate, beads were washed, and ADPr-peptides were eluted with 1% TFA in 50% ACN and dried under vacuum.

### Cross-linking mass spectrometry (XL-MS)

RcaT-Sen2*, L7/L12 and Bis(sulfosuccinimidyl) suberate (BS3) were combined at final concentrations of 15 μM, 45 μM and 1 mM, respectively, in 50 μL XL-MS buffer (10 mM sodium phosphate, 100 mM NaCl, pH 7.6). Reactions were incubated for 30 min at room temperature and quenched by adding 100 mM Tris-HCl, pH 8.0, followed by incubation for 10 min at room temperature. Cross-linked products were initially assessed by SDS–PAGE before preparation for XL-MS. For XL-MS, the protein sample was digested directly by adding 5 mM TCEP and 20 mM 2-chloroacetamide (CAA) and trypsin in a 1:50 ratio by mass (protease to protein) overnight. Peptides were desalted using an Oasis HLB μElution Plate (Waters) according to the manufacturer’s protocol and dried by vacuum centrifugation. Cross-linked peptides were enriched by size-exclusion chromatography, as previously described^110^. The resulting peptide samples were then reconstituted in 4% (v/v) ACN containing 1% (v/v) formic acid (FA).

### High-throughput peptide-centric local stability assay (HT-PELSA)

HT-PELSA was performed as described^38,111^ with modifications. An overnight LB culture of *E. coli* K-12 BW25113 was diluted 1:1,000 into 20 mL LB and grown aerobically at 37 °C with shaking to OD600 ≈ 2. Cells were pelleted, washed 3× in ice-cold PBS and stored at −80 °C. Pellets were resuspended in lysis buffer (PBS, 1% (v/v) protease inhibitor cocktail, 50 µg mL^-1^ lysozyme (Sigma-Aldrich, L7386), 10 mM MgCl_2_), incubated for 20 min at 22 °C, lysed by three freeze–thaw cycles and adjusted to 1.2 mg/mL protein (BCA assay). Lysate (60 µL) was incubated for 30 min at 22 °C with 6.6 µL catalytically inactive RcaT-Sen2* (5 µM final) or 6.6 µL storage buffer (*n* = 4). Samples were digested, quenched and further processed as described previously^38^.

### LC-MS acquisition

Except for HT-PELSA, peptides were trapped on a µ-Precolumn C18 PepMap 100 cartridge (Thermo Fisher Scientific) in 0.05% TFA and separated on a nanoEase M/Z HSS T3 column (75 µm × 250 mm, 1.8 µm; Waters) with an UltiMate 3000 RSLCnano system (Thermo Fisher Scientific) at 0.3 µL min⁻¹. Solvent A was 0.1% formic acid and 3% DMSO in water, and solvent B was 0.1% formic acid and 3% DMSO in acetonitrile. Full-proteome TMT samples were separated with a 120-min method (8-28% B over 104 min), and ADPr-enriched, polysome and cross-linked samples with a 60-min method (8-25% B over 39 min, or 41 min for cross-linked samples). Peptides were ionized by nano-electrospray in positive-ion mode. Unless stated otherwise, MS1 and MS2 spectra were acquired in the Orbitrap; complete instrument methods are embedded in the deposited raw files and described in the PRIDE upload, and are detailed in Supplementary Table 6.

Full-proteome TMT samples were analysed on a Q Exactive Plus by DDA. MS1 spectra (m/z 375-1,200) were acquired at a resolution of 70,000, and precursors with charge 2-4 were isolated (0.7 m/z), fragmented by HCD (NCE 30%) and analysed at a resolution of 35,000, with 30 s dynamic exclusion. ADPr-enriched samples were analysed on an Orbitrap Fusion Lumos. For DDA, MS1 spectra (m/z 300-1,650) were acquired at a resolution of 120,000, and precursors with charge 2-7 were fragmented by EThcD (calibrated charge-dependent ETD with 20% supplemental HCD activation) and analysed at 30,000 resolution (first mass m/z 110). For PRM, a method built in Skyline^112^ (v26.1.0.266) alternated an MS1 scan (m/z 300-1,200, 120,000 resolution) with scheduled MS2 scans (1.5 m/z isolation, EThcD as above, 30,000 resolution) of histidine-ADP-ribosylated RF peptides and their glutamine-methylated forms (Supplementary Table 1) in 2 s cycles.

Cross-linked peptides were analysed on an Orbitrap Fusion Lumos by DDA, with MS1 spectra (m/z 350-1,700) at 120,000 resolution and HCD fragmentation (NCE 32%) of precursors with charge 4-8, analysed at a resolution of 30,000 with 30 s dynamic exclusion. Polysome fractions were analysed on an Orbitrap Exploris 480 by DIA. MS1 spectra (m/z 420-680) were acquired at a resolution of 60,000, followed by 10 m/z isolation windows covering m/z 430-670, with HCD fragmentation (NCE 28%) and MS2 spectra (m/z 200-1,800) at a resolution of 30,000. HT-PELSA peptides were separated on a Vanquish Neo UHPLC system (Thermo Fisher Scientific) with an Aurora column (25 cm × 75 µm, 1.7 µm; Ionopticks) at 300 nL min⁻¹ over a 40-min method (5-26% B over 29.7 min) and analysed on an Orbitrap Astral by DIA.

MS1 spectra (m/z 430-680) were acquired in the Orbitrap at 240,000 resolution, and MS2 spectra (m/z 150-2,000) in the Astral analyser using 2 m/z windows and HCD (NCE 25).

### Proteomics data analysis

Raw files were converted to mzML (MSConvert^113^) and searched with MSFragger^33^ in FragPipe (v24.0) against the databases below, with reversed decoys and common contaminants appended. Unless stated otherwise, searches used fully tryptic peptides of 7– 50 residues and a 20 ppm fragment tolerance. Cysteine carbamidomethylation was a fixed modification, and methionine oxidation and protein N-terminal acetylation were variable modifications (at most 3 per peptide). Proteins were inferred with ProteinProphet in Philosopher^114,115^ (v5.1.3) at 1% protein-level FDR.

Full proteome TMTpro 18-plex datasets corresponding to RcaT overexpression and retrons with phage infection, were searched with up to 2 missed cleavages and a ±20 ppm precursor tolerance. TMTpro on lysine was a fixed modification and TMTpro on peptide N-termini a variable modification. PSMs were rescored with Percolator^116^, and picked protein-level FDR was applied^117^. Reporter-ion intensities were quantified with TMT-Integrator^118^ against a virtual reference channel (the average of all channels). In addition to the *E. coli* K-12 proteome, The RcaT dataset contained the RcaT and sfCherry2 sequences and the retron dataset the phage Lust and retron sequences.

Contaminants and proteins without a unique peptide were removed, and only proteins quantified in all channels (of a plex) were kept. Intensities were normalised with vsn (v3.80.0) and tested with limma (v3.68.5). P values were corrected by Benjamini–Hochberg separately for each comparison, and proteins with adjusted P < 0.05 and a fold change > 1.5 were called significant. For RcaT overexpression, unnormalised FragPipe protein intensities were (linear) modelled as ∼0 + strain + replicate, and each RcaT strain was compared with the sfCherry2 control. For the retron infection experiment, each plex was analysed separately with a ∼0 + group model, comparing 20 min with 0 min after Lust infection within each strain. Each plex contained one retron strain and the sfCherry2 control at both time points, in three biological replicates. The Retron-Sen2 comparison came from the Sen2 plex, and the Retron-Eco9 and sfCherry2 comparisons from the Eco9 plex. Phage proteins, and retron proteins of strains absent from a plex, were excluded before multiple-testing correction.

For DDA experiments corresponding to ADPr enriched samples, searches allowed up to 3 missed cleavages, and PSMs were validated with PeptideProphet^119^. An open search (precursor tolerance −150 to +2,000 Da) against the *E. coli* K-12 proteome plus RcaT sequences used localisation-aware delta-mass localisation^120^, Crystal-C^121^ and PTM-Shepherd^122^. A closed search (±20 ppm) against the database was run in labile-modification mode^123^. Histidine ADP-ribosylation (+541.0611 Da) and glutamine methylation (+14.0157 Da) were variable modifications. Sites were localised with PTMProphet^124^ (minimum probability 0.5), and peptides were quantified with IonQuant^125^ (v1.11.20) using MaxLFQ. To annotate ADPr-peptide spectra, unfragmented precursors were first removed with the MSConvert ETD filter, and spectra were then annotated with PDV^126^ and MassSpectrum Analyzer^127^. MassSpectrum Analyzer was run on the converted mzML files and identifications with its EThcD defaults, configured for histidine ADP-ribosylation: ion types b, y, z, z+1, c and MH; neutral-loss ion types MH–H_2_O and MH–NH_3_; 20 ppm tolerance; maximum fragment charge 3. To capture labile ADPr features, diagnostic ions were set to 136.06232, 250.09401, 348.07037, 428.03668 and 584.0902, and neutral losses to 135.05, 249.09, 347.06, 427.03 and 583.08.

PRM data were processed in Skyline^112^(v26.1.0.266) with a spectral library from the RcaT-Eco9 DDA data. Blanks were acquired with a shorter gradient. Because of carryover after high-abundance samples in the toxin-overexpression experiments, the limit of quantification (LoQ) was set at 10× the MS1 precursor area in the preceding blank. A peptide counted as quantified only if all three replicates passed peak-quality criteria (≥6 points per peak) and exceeded the LoQ (see annotation in Skyline). In the Lust infection experiments (three biological replicates per strain and time point), changes between 0 and 20 min were tested on log2 MS1 areas by two-sided paired t-tests with Benjamini–Hochberg correction. All PRM data, including omitted samples, have been deposited.

### Cross-linking mass spectrometry (XL-MS) data analysis

Cross-linked peptides were identified with pLink^128^(v.3.0.17). MS2 spectra were extracted from the raw files with pParse^129^ and searched against a database of two protein sequences (RcaT-Sen2* and L7/L12). Trypsin was set as the protease with up to three missed cleavages, and peptides of 7–50 amino acids and 600–6,000 Da were considered. Carbamidomethylation of cysteine (+57.021 Da) was set as a fixed modification; acetylation of the protein N terminus (+42.011 Da) and oxidation of methionine (+15.995 Da) were set as variable modifications. BS3 (cross-link +138.068 Da; monolink +156.079 Da) was set as the cross-linker. Precursor and fragment mass tolerances were set to 20 parts per million (ppm) each for HCD spectra. Identifications were filtered to a precursor mass deviation of ±10 ppm and a false-discovery rate (FDR) of 5% at the peptide-pair level, estimated separately for intraprotein and interprotein cross-links.

### Proteomics data analysis for polysome profiling

The 72 DIA runs were analysed with DIA-NN^130^ (v2.3.1) against a library predicted in silico from the *E. coli* K-12 proteome plus RcaT-Sen2, sfCherry2 and contaminant sequences. Settings were trypsin with up to 2 missed cleavages, N-terminal methionine excision and peptides of 7–30 residues. Cysteine carbamidomethylation was a fixed modification, and methionine oxidation and N-terminal acetylation were variable modifications (at most 1 per peptide). Match-between-runs was enabled, protein groups were inferred at the gene level, and quantification used legacy (non-QuantUMS) mode, with contaminant peptides excluded from normalisation. Full parameters and the log file are deposited in PRIDE. The DIA-NN report was filtered at 1% precursor, protein-group and library protein-group q-value, and protein intensities were calculated by MaxLFQ using the diann R package (https://github.com/vdemichev/diann-rpackage/blob/master/R/diann-R.R). Gene-level quantities from proteotypic peptides were used, except for 59 protein groups with non-UniProt FASTA headers, for which protein-group quantities were used. Each gradient fraction was analysed separately in R. Intensities were normalised by median-of-ratios using proteins quantified in all runs, log_2_-transformed, and filtered to proteins quantified in all three replicates of at least one condition. Missing values were imputed (MinProb, q = 0.01; imputeLCMD) only for proteins detected in at most one replicate of a condition. RcaT-Sen2 and RcaT-Sen2* were compared with limma (≥2 values per condition; Benjamini–Hochberg correction; adjusted P < 0.05, fold change > 1.5). Proteins detected in all replicates of one condition and none of the other were reported as condition-exclusive.

### Proteomics data analysis/processing for HT-PELSA

Raw files were analysed with DIA-NN (v1.8.1) in directDIA mode against an in silico predicted spectral library generated from FASTA files (carbamidomethylation of cysteine, N-terminal methionine excision, two missed cleavages, precursor m/z 430–680). Precursor FDR was 1%, protein inference was set to genes, MBR was enabled, quantification used robust LC (high precision) and cross-run normalization was RT-dependent; all other settings were left at default. In R, precursor intensities were aggregated to peptide level, peptides with any missing value were removed and the remainder were compared by empirical Bayes-moderated t-statistics (limma v3.58.1).

### RcaT-L7/L12 model building

Complexes of RcaT-Sen2 or RcaT-Eco9 with *E. coli* L7/L12 were predicted using the AlphaFold 3 Server^131^. Each RcaT effector was modelled separately with either full-length L7/L12 or its CTD (residues 53–121) at a 1:1 stoichiometry (Extended Data Fig. 3c–f). The RcaT-Sen2–L7/L12 predictions showed a different arrangement and had lower confidence than those for RcaT-Eco9–L7/L12. We therefore used the RcaT-Eco9–L7/L12 predictions as references to build a model of the RcaT-Sen2–L7/L12 complex. To build the model, monomeric RcaT-Sen2 was predicted with the N-terminal TEV-cleavage scar GAMG to match the purified RcaT-Sen2* protein. The CTD of the predicted RcaT-Sen2 structure was superposed onto the corresponding domain of RcaT-Eco9 in the RcaT-Eco9–L7/L12 model (Extended Data Fig. 3g). Side-chain rotamers of RcaT-Sen2 residues at the predicted interface were adjusted, where possible, to match the corresponding rotamers in RcaT-Eco9 (Extended Data Fig. 3h). RcaT-Eco9 was subsequently removed, yielding a model containing RcaT-Sen2 and the L7/L12. Experimentally identified intermolecular BS3 cross-links between RcaT-Sen2* and L7/L12 were mapped onto the resulting complex. Distances were measured between the Cα atoms of cross-linked residues. All intermolecular cross-links with an xiView score^132^ of at least 0.75 were displayed on the final model (Fig. 3e). All inter- and most intra-protein cross-links were within the maximum distance threshold of 30 Å used for BS3^41^ (Supplementary Table 2).

### Homology search for Phage-encoded RFs and phylogenetic analysis

We searched for putative viral release factor homologues in viral sequence databases using domain-based searches. Specifically, INPHARED (release of 14 April 2025) and IMG/VR v4.1 were searched using Pfam profile hidden Markov models (HMMs) for the PCRF codon-recognition domain (PF03462) and the RF-1 catalytic domain (PF00472), with a per-domain E-value filter of < 1 × 10^-10^. A phage protein was defined as a putative release factor homologue if it carried both domains and was between 80% and 120% of the length of *E. coli* RF1. This search yielded 356 proteins from IMG/VR and 17 from INPHARED, resulting in a total of 373 proteins. These proteins were clustered at 90 % sequence identity and 90 % sequence coverage using MMseqs2 v16.747c6 (easy-cluster --min-seq-id 0.90 -c 0.90 --cov-mode 0). One representative per cluster was retained, yielding 161 proteins from IMG/VR and 4 from INPHARED, for a total of 165 representative phage proteins.

For the phylogenetic analysis, protein sequences were aligned with MAFFT v7.520 (--auto), and alignment columns with gaps in more than 90 % of sequences were removed. Maximum-likelihood trees were inferred with IQ-TREE v3.0.1, with the substitution model selected by ModelFinder (BIC, Bayesian information criterion). Trees were rooted with PrfH sequences as the outgroup (see below). To provide phylogenetic context, we included bacterial RF1, RF2 and PrfH protein sequences retrieved from UniProt across 26 bacterial phyla. These bacterial reference proteins were clustered using the same settings as described above for phage proteins. For the phylogenetic tree in Fig. 5c, we included one bacterial RF1 and one RF2 sequence per phylum as references, together with 12 PrfH sequences and *E. coli* RF1 (UniProt accession P0A7I0) and RF2 (UniProt accession P07012), for a total of 66 bacterial sequences. For the phylogenetic tree in Extended Data Fig. 8b, we sampled up to 100 sequences per release factor type (RF1 or RF2) per phylum, with a maximum of one sequence per genus for each release factor type, as well as 100 PrfH sequences, for a total of 1,821 bacterial sequences. Both trees contain the same 165 phage representatives.

## Supplementary information

Supplementary Table 1 | Target peptides for parallel reaction monitoring

Supplementary Table 2 | Cross-link distances mapped onto the RcaT-Sen2 – L7/L12 model

Supplementary Table 3 | Quantification and statistical analysis of polysome profiles

Supplementary Table 4 | Cryo-ET data collection and subtomogram averaging statistics

Supplementary Table 5 | Strains, plasmids and primers used in this study

Supplementary Table 6 | MS acquisition parameters used in all MS experiments

## Data availability

The mass spectrometry proteomics data have been deposited to the ProteomeXchange Consortium via the PRIDE partner repository under the dataset identifier PXD087120 for cross-linking data and PXD087917 for all other proteomics data. The RcaT-Sen2 – L7/L12 model is available in ModelArchive at: https://www.modelarchive.org/doi/10.5452/ma-zuoui. Ribo-seq data can be accessed via Gene Expression Omnibus under the dataset identifier GSE355466. Subtomogram average maps have been deposited in the EMDB (EMDBs 100891-100900, 100902-100907). All biological materials generated in this study, including plasmids and bacterial strains, are available upon request.

## Code availability

The code used for data analysis in this study was adapted from previously published code and is available from the corresponding authors upon request.

## Acknowledgments

We thank Ilya Osterman and Jacob Bobonis for inspiring discussions and feedback. We thank all members of the Typas and Savitski groups for providing constructive feedback on this study. We thank the Proteomics Core Facility (PCF) at EMBL Heidelberg for technical assistance with proteomics, and the EMBL Heidelberg Genomics Core Facility (GeneCore) for assistance with sequencing. We are grateful to EMBL IT and T. Hoffmann for HPC use, and to J. Bartho and S. Unger from the EMBL cryo-EM platform. We also thank the EMBL Protein Expression and Purification Core Facility (PEPCF) for providing plasmids, reagents (Sm nuclease, His-TEV protease and His-SenP2 protease), and especially Karine Lapouge for access to the biophysics platform and helpful discussions. We thank M. T. Laub for providing phage Lust. We acknowledge the support of the Heidelberg Biosciences International Graduate School (HBIGS) of which K.J. is a member.

## Author contributions

A.T., F.C. and M.M.S. conceived the project. F.C., P.S., W.X. and A.L.J.Y. constructed plasmids. F.C., W.X., P.S. and S.M. performed microbiology and phage infection assays. P.S. and W.X. purified proteins. P.S. performed in vitro ADP-ribosylation, TXTL and peptidyl-tRNA mobility shift assays. F.C. performed ribosome co-sedimentation experiments. P.S. performed the AlphaFold 3 predictions and model building. A.L.J.Y. and W.X. performed the spot-plate assays. S.M. and K.J. performed polysome profiling and Ribo-seq under the supervision of G.K.; S.M. analyzed the polysome profiling data and K.J. analyzed the Ribo-seq data. J.M.D. performed cryo-ET experiments and analyzed the data under the supervision of J.M.. J.J. and P.S. performed crosslinking experiments and analyzed the data. T.B. and I.B. developed the ADPr-enrichment method, and I.B. prepared MS samples. T.B. made the initial observation of ADPr in this system. J.J.S. supported with methods and instruments for MS experiments. S.M. developed the PRM assay, analyzed the resulting data, and also analyzed the MS experiments for toxin overexpression and retron expression. K.L. and W.X. performed HT-PELSA and analyzed the data. N.K. performed the RF homology search and phylogenetic analysis. A.T., M.M.S., J.M., G.K and M.W supervised the project. P.S., S.M. and W.X. generated figures. A.T., M.M.S., P.S., F.C., S.M. and W.X wrote the manuscript with input from all authors. All authors discussed the results and approved the manuscript.

## Materials & Correspondence

Correspondence and requests for materials should be addressed to M.M.S. or A.T.

